# Evolution of transient RNA structures in the influenza A virus hemagglutinin gene

**DOI:** 10.64898/2026.12.21.775872

**Authors:** Kimberly R. Sabsay, Qiqi Yang, Maaike S. Grimm, Benjamin B. Larsen, Bryan T. Grenfell, Mathilde Richard, Aartjan J.W. te Velthuis

**Affiliations:** Lewis Thomas Laboratory, Department of Molecular Biology; Princeton University, 08544 New Jersey, United States; Lewis Sigler Institute, Princeton University, 08544 New Jersey, United States; Department of Ecology and Evolutionary Biology, Princeton University, Princeton, NJ 08544, USA; Department of Viroscience, Erasmus Medical Center; 3000 CA Rotterdam, The Netherlands

**Keywords:** influenza A virus, multi-basic cleavage site, t-loop, transient RNA, RNA polymerase, RdRp, stuttering, highly pathogenic, avian influenza

## Abstract

Outbreaks of high pathogenic avian influenza A viruses (HPAIV) can have devastating impacts on wild and domesticated bird populations as well as mammals. HPAIV can emerge from low pathogenic influenza A viruses (LPAIV) through insertion of a furin-cleavable multi-basic cleavage site (MBCS) in the viral hemagglutinin (HA) protein. Recent molecular and structural analyses have shown that an MBCS can emerge when the IAV RNA polymerase gets trapped in a transient RNA structure, while copying an A-rich sequence. Here we studied the thermodynamic landscape of the RNA trapping structure across ∼60 years of H5Nx HA evolution, totaling 42,688 sequences, to aid current and future surveillance. We find that prior to the emergence of the Gs/Gd lineage, the transient RNA structure landscape around the MBCS evolved little. However, after emergence of the Gs/Gd lineage, transient RNA structures were stabilized and reassorted with various other subtypes. This stabilization coincided with an increase in MBCS amino acid sequence variation, and it was followed by independent destabilization events in various clades without a loss of the MBCS, suggesting that destabilization of the transient RNA structure contributes to the fitness of recent H5 isolates. Overall, our analysis reveals continued evolution in the thermodynamic landscape of the HA gene and RNA structure-based mutations that may have contributed to the spread of H5Nx.

## Introduction

Influenza A viruses (IAV) are segmented negative-strand RNA viruses that infect birds and mammals. The IAV genome consists of 8 viral RNA (vRNA) segments, which encode at least 11 proteins, including the two surface glycoproteins hemagglutinin (HA) and neuraminidase (NA). Based on the distinct antigenic properties of HA and NA, IAVs are classified into 18 HA and 11 NA subtypes (1). The majority (H1-16 and N1-9) are found in aquatic birds, the main natural reservoir of IAV, while H17-18 and N10-11 are found in bats. In addition to the natural avian reservoirs, several mammalian-adapted IAV reservoirs exist in horses, swine, and cows (2).

At least four recent influenza pandemics were caused by an IAV strain that contained one or more vRNA segments that originated in an avian IAV (3). In birds, IAV infections are typically asymptomatic and these strains are therefore called low pathogenic avian IAVs (LPAIV) (4, 5). However, over the last ∼65 years, the avian IAV ecology and its pathogenicity have been changing through the emergence of highly pathogenic avian IAV (HPAIV) strains (6). To date, over 50 independent HPAIV outbreaks have been documented and linked to spillovers into humans, human deaths, and sustained mammal-to-mammal transmission within and amongst cows, pigs, minks, and seals (4, 7–11). In particular, the Goose/Guangdong HA lineage (Gs/Gd) has been a key driver in this dramatic shift in HPAIV ecology (12). Although it not fully certain which LPAIV was the precursor of the Gs/Gd H5N1 lineage, the lineage has reassorted with many other subtypes, including H5N5, H5N6 and H5N8, which contributed to the spread of the Gs/Gd genetic features (13–15).

In birds, the HA protein plays a critical role in the pathogenicity of HPAIVs. The HA protein forms a homotrimer on the surface of IAV virions (16). The receptor binding site (RBS) of the HA protein binds sialic acid (SA) (17–22) or histocompatibility complex class II (MHC-II) (23). A critical step in the role of HA in HPIAV pathogenicity is the cleavage of the H0 precursor protein into HA1 and HA2 by host cell proteases (24–28). LPAIV express an HA0 with a cleavage site that consists of a single arginine (R) upstream of a glycine (G) (in the context of R/GLF; here the forward slash indicates the cleavage site) that is hydrolyzed by trypsin-like proteases expressed in epithelial and mucous tissues (29). In contrast, the HA0 expressed by HPAIVs contains a multi-basic cleavage site (MBCS) that contains multiple arginine (R) and/or lysine (K) residues upstream of the conserved R/GLF (30). These additional positively charged amino acids allow furin-like proteases to cleave H0 (31), which results in a broader tissue tropism and higher viral titers, and ultimately multi-organ damage and higher morbidity and mortality in birds as well as zoonotic infections (10, 32, 33).

MBCSs have evolved independently in many IAV strains, including avian H7Nx and H5Nx subtypes, and different mechanisms have been proposed for MBCS emergence, including recombination and polymerase slippage through product–template duplex thermodynamics (34–39). The evolution of H5 subtypes from LPAIV (cleavage site RETR/G or similar) to an HPAIV site (cleavage site RRKKR/G or similar) involves the insertion of A-rich codons (40, 41). A recent study provided computational, cell culture experimental, and structural evidence that a transient RNA element (also referred to as template loop [t-loop] or polymerase trap; Fig. 1) in combination with an A-rich sequence could cause RNA polymerase pausing and stuttering in the HA gene, and trigger nucleotide insertion or deletion (42). Specifically, it was proposed that these insertions or deletions mainly occur when the RNA polymerase uses the replicative intermediate of RNA synthesis, the complementary RNA (cRNA), as the template to make new vRNA molecules.

**Figure 1:**
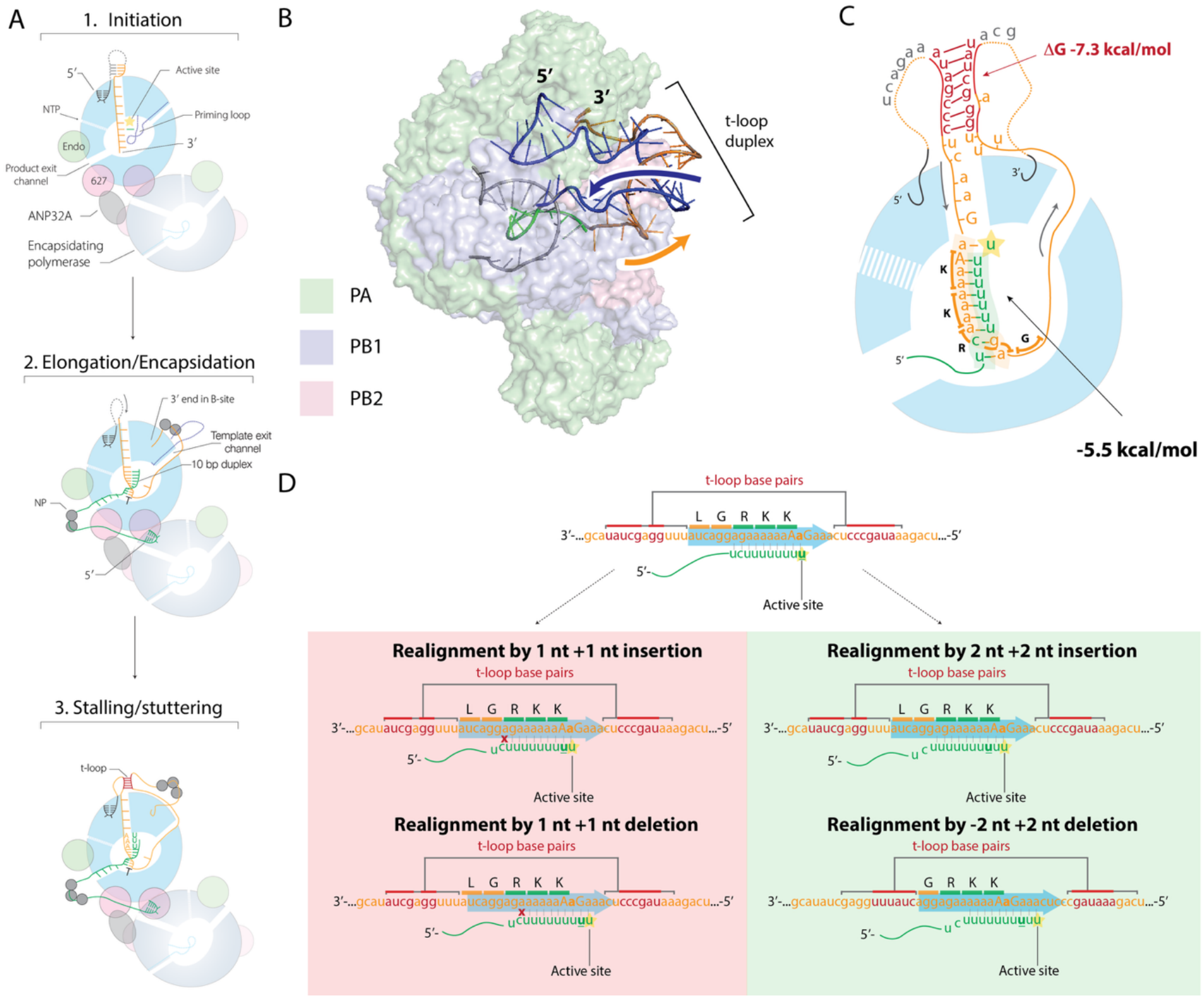
Models of template-loop formation, realignment, and stuttering. (**A**) Schematic of the IAV RNA polymerase initiation, elongation and stuttering steps. The three RNA polymerase subunits are colored blue (PB1), PA (green) and PB2 (pink). The auxiliary endonuclease and cap-binding domains of PA and PB2, respectively, are labelled Endo and Cap. The viral NP is shown as gray spheres. (**B**) Cryo-EM structure illustrating the influenza A virus RNA polymerase trapped by a t-loop duplex (PDB 9RAG). The 5’ and 3’ ends of the RNA template are colored blue and orange, respectively. (**C**) Model of the RNA polymerase in the “a” template location with the active site denoted by a yellow star and (**D**) the respective product-template duplexes that can form before and after realignment. Realignment options that require mismatches (highlighted with a red cross) are shaded red, while those that do not require mismatches are shaded green. Realignment options that may result in an insertion (top) and deletion (bottom) are shown. Additional models are shown in Fig. S1.

Presently, it is not known if the transient RNA structure landscape after MBCS emergence evolves and if different RNA polymerase trapping structures are correlated with wider spread of the MBCS sequence and fitter viruses. To address this question, we classified 42,688 H5Nx HA sequences by their free energy (ΔG) landscape. We subsequently mapped the ΔG landscapes onto the corresponding HA phylogenetic trees to reveal how transient RNA structures and the MBCSs evolve. We find that sequences with emerging MBCSs typically have a ΔG around -7 kcal/mol. Prior to the emergence of the Gs/Gd lineage, this ΔG landscape evolved little. However, after Gs/Gd lineage emergence, the ΔG within the HA gene was stabilized and the resulting gene reassorted with various other subtypes. Next, destabilization occurred independently in various H5Nx clades, with recent H5Nx clades showing fully destabilized transient RNA structures, suggesting a key role for the evolution of the transient RNA structure in virus fitness. Overall, our findings help us better understand how HPAIV evolve at the nucleotide and RNA structure level.

## Results

### Free energy, realignment, and transient RNA elements

Current mutational and structural data suggest that transient RNA structure formation can increase RNA polymerase stuttering, leading to insertions/deletions in the product strand (43). How stuttering occurs at the molecular levels is not fully understood. Interestingly, prior to initiation, the 5’ and 3’ promoter strands form a 4-bp duplex above the template entry channel (Fig. 1A, step 1) (44). To initiate RNA synthesis, the 3’ end is next translocated to the active site, which is located approximately 4 nt from the surface of the RNA polymerase (Fig. 1A). When at least four base-pairs have been formed in the product-template channel, the 4-bp duplex outside the entry channel must unzip. This can occur because the insertion of an additional NTP balances duplex formation and base-pair disruption. If the 4-bp duplex were longer or its sequence changed, the efficiency of the transition to elongation would be altered, in line with previous mutational studies (45). Continued nucleotide incorporation leads to the formation of a 10-bp duplex in the product-template channel (Fig. 1A, step 2) and an eventual split of the growing duplex at the junction where the template and product exit channels lead the RNA to the surface of the RNA polymerase (46) (Fig. 1A, step 2).

To trigger insertions/deletions during the elongation process, the processivity of the RNA polymerase must be impeded and the 10-bp product-template duplex unwound to allow template realignment relative to the product RNA. Backtracking of the template relative to the product will lead to insertions, whereas forward sliding of the template will lead to deletions. However, not every realignment position is conducive to reinitiation, because incorrect base-pairing elicits a ΔG penalty. Realignment is also likely preceded by RNA polymerase pausing. While single-molecule experiments have observed sequence-independent pausing and backtracking of the viral RNA polymerase (47), data indicate that a force that impedes RNA polymerase processivity increases the likelihood for pausing. A possible force that causes RNA polymerase stalling is the transient RNA “template loop” duplex, which is a structure that can form when bases that are approaching the entry channel base pair with bases that are leaving the exit channel (Fig. 1A-B, step 3). Full RNA polymerase stalling *in vitro* was previously observed using a transient RNA duplex with a ΔG of approximately -10 kcal/mol (48).

Using a previously used experimental sequence (5’-aaaAaGaaaaaagag-3’; Fig. 1C-D), we can illustrate the sequence of events that may lead to stuttering during the replication of an HA cRNA. It is important to note that this sequence is already relatively A-rich, which is not the case in LPAIVs. The representative sequence has been observed to produce products with likely insertions at two sites (“A” and “G” in the sequence), and mutation of the “A” site abolished insertions (43). In Fig. 1D and S1, we have drawn the position of the active site of the RNA polymerase (light blue) on that MBCS sequence in three different positions, i.e., the “A” (top), “G” (middle), or “a” (bottom), the latter of which resides between the A and G bases. At the three positions, the template-product duplex has a ΔG of -7.5, -5.5, and -6.8 kcal/mol, respectively (Fig. 1D, S1), whereas the t-loop that forms around the RNA polymerase has a ΔG of -7.3 kcal/mol. This suggests that the product-template duplexes “A” and “G” are close to energetic equilibrium with the t-loop duplex (Fig. S1), while duplex “a” is less stable than the t-loop and thus more likely to support realignment (Fig. 1D).

Presently, we do not know where the energy to “unzip” a 10-bp duplex and allow realignment comes from. In solution, duplexes can fray at their termini, and this process is used by passive helicases to unwind DNA or RNA duplexes (49). Such a passive process would predict that duplex “a” is broken more frequently than duplex “A”, and thus that incorporations happen after realignment from this position. Unzipping of the duplex could be coupled to nucleotide incorporation and partial unzipping of the transient RNA structure or the formation of an alternative transient RNA structure from nearby sequences. When the ΔG of the (alternative) t-loop duplex is higher (or lower) than the ΔG of the product-template duplex, rezipping of the original t-loop (or formation of the alternative t-loop) could occur, which would generate a force that destabilizes the product-template duplex.

If realignment occurs, the template will move relative to the product RNA. This movement could occur in either direction. Backtracking of the RNA polymerase will support insertions, as the same sequence of the template is used a second time. In contrast, forward sliding will result in a deletion because a sequence of the template is skipped. Considering the schematics in Fig. 1D and S1, the template may maintain eight Watson-Crick base pairs in the product-template channel when it is translocated 2 bases backward relative to the product for duplexes “A” and “a” (green box) or 2 based forward for duplex “a”. Previous sequence analyses showed that mutation of “A” to G abolishes the insertion frequency (43). Using the realignment framework, we can now see that realignment of RNA products on the mutant templates would lead to A:C mismatches and thus be unfavorable. Similarly, realignment of the wildtype sequence by a single nucleotide leads to a mismatch using all duplexes as starting point (red box). Moreover, for duplex “G”, 2-nt realignments also lead to mismatches between the template and the product strand, making realignment less likely after the formation of this duplex (Fig. S1). Overall, this suggests that insertions/deletions likely occur after realignment from duplex “a” (Fig. 1D), while the RNA polymerase will be more likely to escape the MBCS when duplex “G” forms (Fig. S1). Together, this analysis suggests that if H5Nx sequences were to evolve to limit stuttering, this could be achieved by destabilization of the t-loop that forms when the RNA polymerase is in the “a” position or by point mutations that reduce realignment.

### Calculating the likelihood of t-loop formation in a cRNA template

The stability of a t-loop is dependent on the sequence and length of the duplex. We can calculate the ΔG of a putative t-loop for each nt in the template using a sliding window algorithm (Fig. 2A) (50–52). In this analysis, we define the second 3’ nucleotide of an HA sequence as the initial starting nucleotide (i), the footprint of the RNA polymerase as 20 nucleotides (i+20), and the footprint of NP as 24 nt. The location of the active site is defined as nucleotide 16 of the polymerase footprint (i+16). After identification of putative transient RNA duplex sites in the HA sequence, we calculate the percentage of purines in the active site for each template position. For this purpose, we define the active site window to be the 4 nucleotides upstream and downstream of the active site nucleotide (i+16).

**Figure 2:**
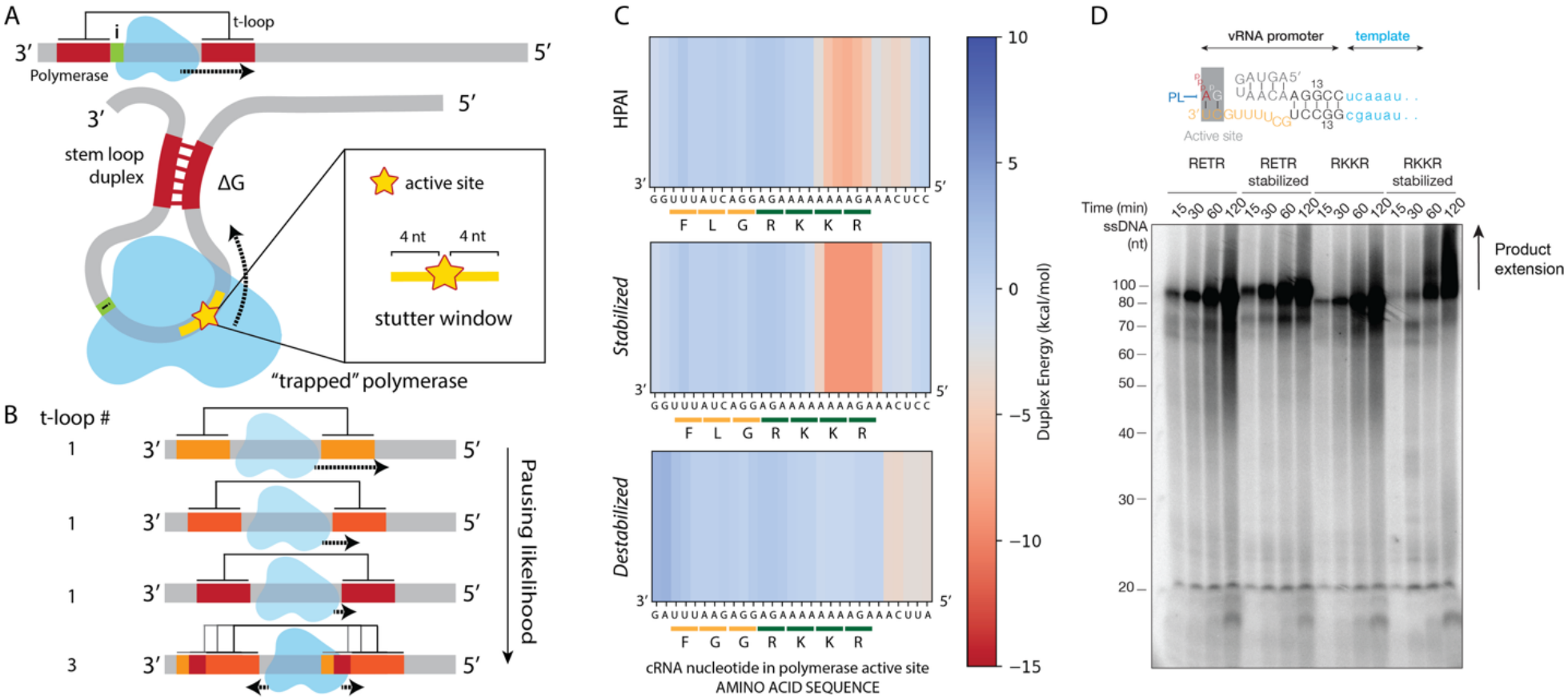
Modeling of template-loop formation potential along an RNA template. (**A**) Schematic of the sliding window model that was used to calculate the energy potential of t-loops HA cRNA templates. The schematic shows the parameters involved, starting with a polymerase (blue) reading the cRNA template (grey) from 3’ to 5’ one nucleotide “i” (light green) at a time. The position of the active site in the RNA polymerase is indicated with a yellow star. A transient RNA structure is predicted by taking the upstream and downstream template bases (red) and computing the ΔG in kcal/mol for the potential duplex. (**B**) Comparison of the effect of different t-loop strengths and staggered t-loops (bottom) on RNA polymerase pausing. Arrows indicated RNA polymerase movement. (**C**) Example heatmaps produced by the model using experimentally verified HPAI HA sequences described by Funk et al 2026. Middle panel shows a mutated HPAIV sequence in which the stem of the t-loop is stabilized. Bottom panel shows an HPAIV sequence that was mutated to destabilize the stem. (**D**) Denaturing PAGE analysis of purified H5N1 RNA polymerase activity *in vitro* on model templates containing a vRNA promoter and a cRNA sequence downstream representing the HA transient structure. The template encoded either a non-MBCS sequence (RETR) or the MBCS sequence (RKKR) in combination with either a wildtype or the stabilized transient RNA structure as in panel C. The increased extension of the product RNA is indicated with an arrow.

For each translocation of the RNA polymerase (i), we use 10 nt upstream and downstream of the RNA polymerase to calculate the potential for transient RNA duplex formation (upstream i-10 to i, and downstream i+21 to i+30). The 10-nt window is a relatively conservative parameter that balances the maximum number of nucleotides that may be released by NP upon template entry, an increase in alternative structures as the number of nucleotides involved increases, and computational cost. As shown in the model and structure of a transient RNA duplex (Fig. 1B-C, 2A), the upstream and downstream t-loop sequences are aligned antiparallel, and the ΔG of the duplex can thus be calculated using duplexFold of the ViennaRNA package. The sliding window analysis not only enables us to identify t-loops with different ΔG values, but also consecutively placed elements, which can contribute to RNA polymerase stalling as well (Fig. 2B).

As previous explanations for polymerase slippage and stalling involve adjacent RNA structures, like stem-loops (53), we identified competing secondary structures both upstream and downstream of the RNA polymerase footprint by calculating the potential for intrinsic RNA folding with ViennaRNA co-fold. For these computations we used the complete up- or downstream sequence that was not bound by NP (i.e., up to 24 nt). Comparing the predicted energy values of the t-loop duplex to the other potential competing structures, we can define the ΔΔG that represents the likelihood of a putative t-loop forming in the presence of other adjacent, putative secondary structures at every position along a viral template. Using previously analyzed sequences, we have confirmed that (1) our script correctly identifies t-loops in these experimentally validated sequences (Fig. 2C) and (2) the stabilized sequence with A bases (proposed to facilitate stuttering) increases the product length with purified H5N1 RNA polymerase (Fig. 2D, indicated with an arrow).

### Distribution of multi-basic cleavage sites in H5Nx HA sequences from GISAID

For our analysis, a total of 43,354 complete H5 HA sequences were downloaded from GISAID on July 15, 2025 (Table S1). The dataset was subsequently filtered to include only nonredundant isolates that contained a complete “GLF” amino acid motif 3’ of the putative MBCS. We define the MBCS site as the sequence of consecutive basic amino acids (R/K) immediately preceding the conserved “GLF” motif. Our filtering resulted in a final HA sequence count of 42,688.

Our H5 dataset is dominated by sequences from the highly prevalent H5N1 subtype (33,223 sequences). Other subtypes, such as H5N8 (3,838 sequences) and H5N6 (2,684 sequences), are less prevalent. This distribution among our sequence set derives in part from surveillance bias as well as prevalence bias in animals sampled. The number of sequences that represent LPAIV isolates is relatively small: only 1995 sequences have a single basic cleavage site and a handful have no basic amino acid preceding the “GLF” motif at all (Fig. S2A). Among the other sequences in our dataset, we observed a wide distribution of unique MBCS-like sequences, both in length and amino acid sequence. However, some MBCS lengths and compositions are dominant (Fig. S2B), in line with previous analyses (54).

### The t-loop duplex energy landscape of the H5Nx HA gene

Our filtered dataset was analyzed using the transient RNA structure prediction model to obtain the putative ΔG landscape of each HA sequence. Comparison of the resulting per-nucleotide transient RNA structure ΔG calculations and the ΔG of competing secondary structures both upstream and downstream of the polymerase indicated that the transient template RNA duplex was the dominant structure near the MBCS (Fig. S3). To speed up and simplify our analyses, only the predicted t-loop ΔG values were subsequently used.

To focus our analyses on the MBCS region in the HA sequences, we used the “GLF” encoding codons as a reference to align energy profiles. The energy landscapes were trimmed 30 nucleotides (10 amino acids) 3’ of the “GLF” motif and 60 nucleotides (20 amino acids) 5’ of the “GLF” motif. The t-loop ΔG values ranged from -15 to +10 kcal/mol for the defined MBCS region. The ΔG landscape of the full dataset showed lower ΔG values near the MBCS site of all H5Nx subtypes analyzed (Fig. 3A).

**Figure 3:**
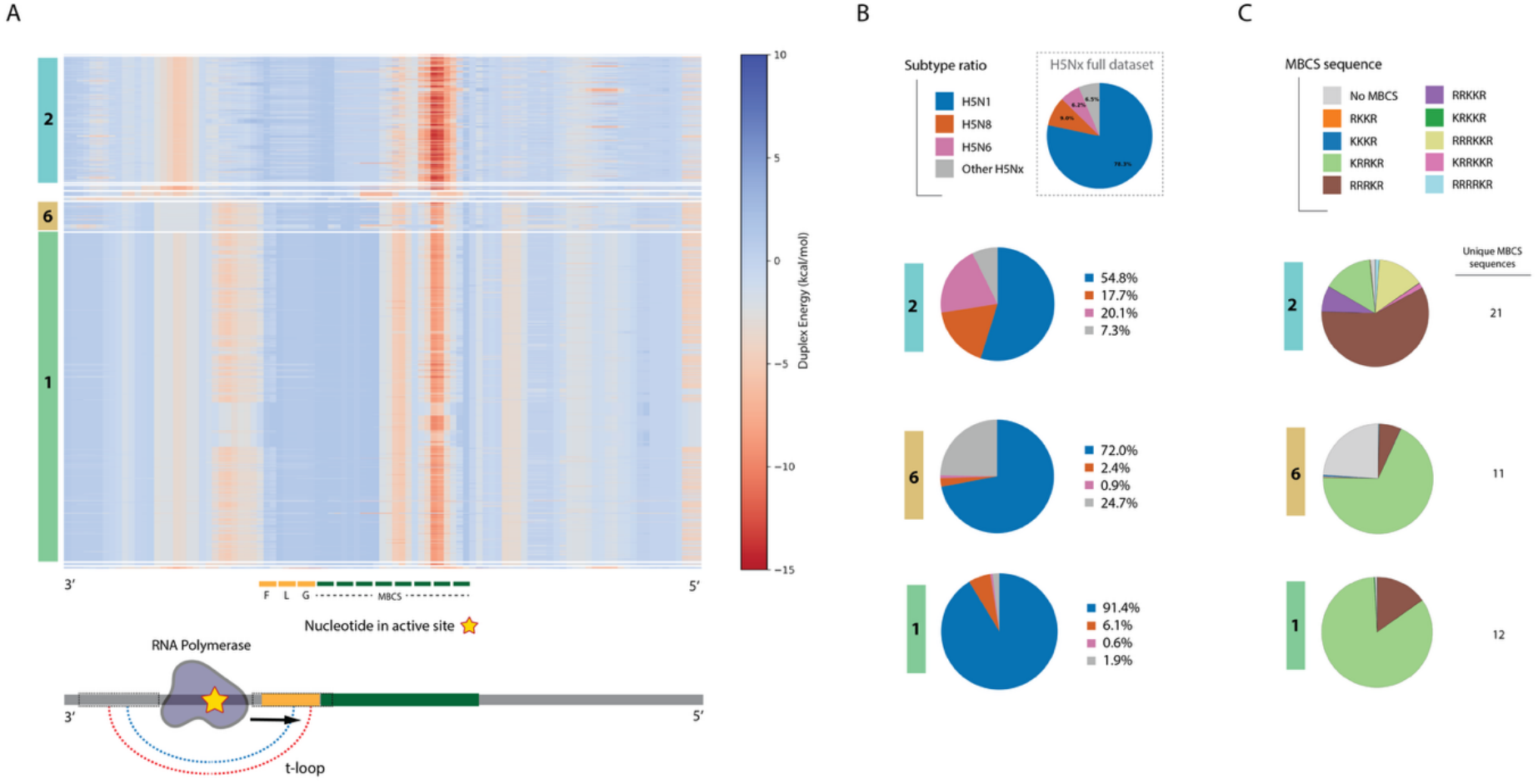
Transient RNA structure energy potential in H5Nx sequences organized by k-means parent clusters. (**A**) The flanked (trimmed) MBCS sequence data are displayed as a heatmap clustered by a single round of k-means clustering (Fig. S4) with the active site nucleotide plotted 3’ to 5’ along the x axis. The “GLF” motif and MBCS region are denoted in yellow and dark green respectively (each bar corresponding to one codon or three nucleotides). (**B**) The subtype distributions in each cluster are depicted as pie charts. (**C**) The distribution of unique MBCS sequences for each cluster are depicted as pie charts.

We subsequently performed a combined k-means clustering analysis of the MBCS energy landscapes on the full H5Nx dataset. The first round of clustering defined 10 clusters, three of which were large enough to break up in smaller clusters. The distribution of subtypes and the MBCS sequences among the first clusters are shown in Fig. 3B and 3C, respectively. Consecutive rounds of k-means clustering reached consolidation in four rounds (Fig. S4).

Inspection of the clusters revealed mixing of the H5Nx subtypes within each cluster (Fig. 3B, S4). For instance, in comparison to the full dataset (77% H5N1, 6% H5N6, and 9% H5N8), the ratio of H5N1 to H5N6 is larger in parent cluster 1, but smaller in parent cluster 2 (Fig. 3B). Parent cluster 6 has the highest proportion of non-MBCS (or LPAIV) isolates. Clustering by each subtype individually shows the distinct subsets of t-loop energy landscapes present for each H5Nx (Fig. S5).

Of all parent clusters, parent cluster 2 has the lowest MBCS-associated ΔG and thus the most stable predicted transient RNA structures, suggesting that the HA sequences in this cluster may have an MBCS that is still evolving through stuttering (Fig. 3A). Indeed, the diversity of unique MBCS sequences within parent cluster 2 is larger than the other clusters, even though parent cluster 1 contains almost three times the number of sequences (Fig. 3C). Overall, these distributions suggest that sequences with a higher ΔG near the MBCS may represent fitter viruses, likely because destabilization of the transient RNA duplex would increase RNA polymerase processivity, in line with in vitro data (51).

### Phylogenetic analysis of ΔG landscape in H5Nx over the last two decades

To explore how the ΔG landscape in H5Nx has and potentially contributed to its fitness, we first built a phylogenetic tree of the complete H5Nx HA sequences belonging to the dominant clade 2.3.4.4 (n = 34,523) using MAFFT and IQTREE-3, and set branches to a timescale in years using TreeTime. The node tips of the trees were down-sampled to 400 sequences for visualization. The associated ΔG landscapes for the down-sampled sequences were plotted in-line with the associated nodes next to each phylogenetic tree (Fig. 4). Analysis of the ΔG landscape shows three main ΔG patterns. Before 2020, we observe staggered t-loops with a ΔG lower than -10 kcal/mol that are present in nearly all subtypes (Fig. 4, box 1). After 2020, two ΔG patterns become dominant that they are heavily enriched with H5N1 sequences and, to a lesser extent, H5N5. Two MBCS amino acid sequences are associated with the two ΔG patterns, suggesting that either the two different MBCS sequences converged on the same ΔG pattern or the MBCS codons underwent continued mutation. The largest group of the two ΔG patterns contained staggered t-loops, similar to the pre-2020 pattern, but with a higher (less stable) ΔG, and the number of staggered t-loops was reduced (Fig. 4, box 2). The smaller group, which consists solely of H5N1 sequences, has t-loops that are almost fully destabilized (Fig. 4, box 3). Overall, this comparison suggests that over time, the ΔG pattern near the MBCS evolves and dominant viruses have an HA that contains a destabilized ΔG pattern.

**Figure 4:**
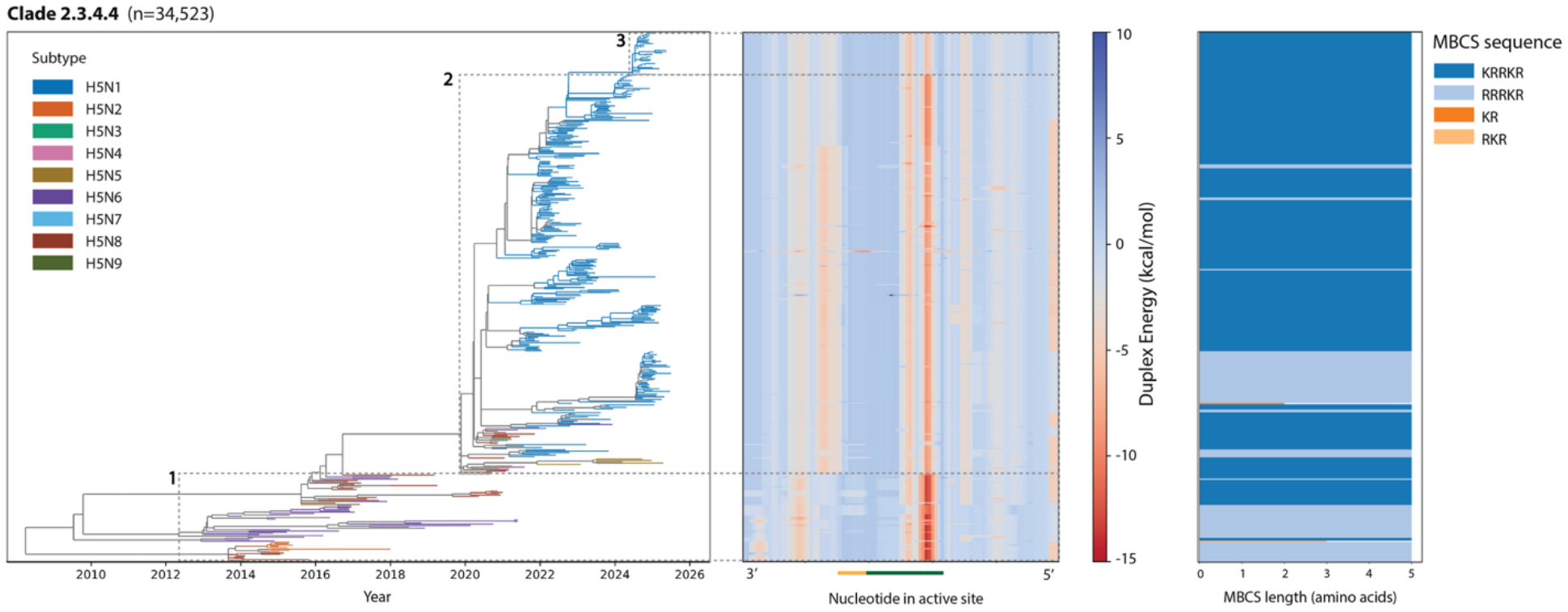
Time based phylogeny with corresponding template-loop energy potential landscapes for H5Nx clade 2.3.4.4. A time-based phylogenetic tree was constructed from the complete H5Nx clade 2.3.4.4 HA sequences using MAFFT alignment, IQTREE-3, and TreeTime. The node tips were subsequently down sampled to n=400 for visualization. The associated heatmap/energy landscape rows are aligned with tree nodes and shown in the middle panel. The subtype classifications are depicted by the colored branches. The mapped MBCS sequence is plotted on the right. The three main ΔG patterns are highlighted with dotted lines and numbered 1, 2 and 3.

### Phylogenetic analysis of ΔG landscape in H5N1

The current H5N1 lineage emerged in 1996 and has been circulating and reassorting with subtypes since. To explore how the ΔG landscape in H5N1 has evolved since 1996 and potentially contributed to its fitness, we built phylogenetic trees of H5N1 (Fig. 5A, Fig. S6). Analysis of the H5N1 ΔG landscape shows that clades prior to 2.3.2.1 had a t-loop with a ΔG between -6 and -8 kcal/mol, while clades that followed, such as 2.3.4 and 2.3.4.3, had t-loops with a ΔG lower than -10 kcal/mol (Fig. 5A, example 1). We also note that although several staggered t-loops remained present, not all gained in strength. Subsequent clades, such as 2.3.4.4b, evolved into sequences with a higher ΔG, and thus a weaker t-loop, and spread widely (Fig. 5A, example 2 and 3). These sequences also contain shorter stretches of staggered t-loops. Interestingly, within the 2.3.4.4b clade, we observe same two ΔG patterns emerge that we observed in Fig. 4. The largest subgroup has ΔG values between -5 and -10 kcal/mol, whereas the smaller subgroup has ΔG values between 0 and -5 kcal/mol. Together, these findings suggest that recent H5N1 isolates have evolved destabilized transient RNA structures, likely to improve the efficiency of replication and limit stuttering in the MBCS. Analysis of the sequences in these two subsets reveals destabilization of the t-loop duplex through point mutation (Fig. 5A, compare examples 2 and 3).

**Figure 5:**
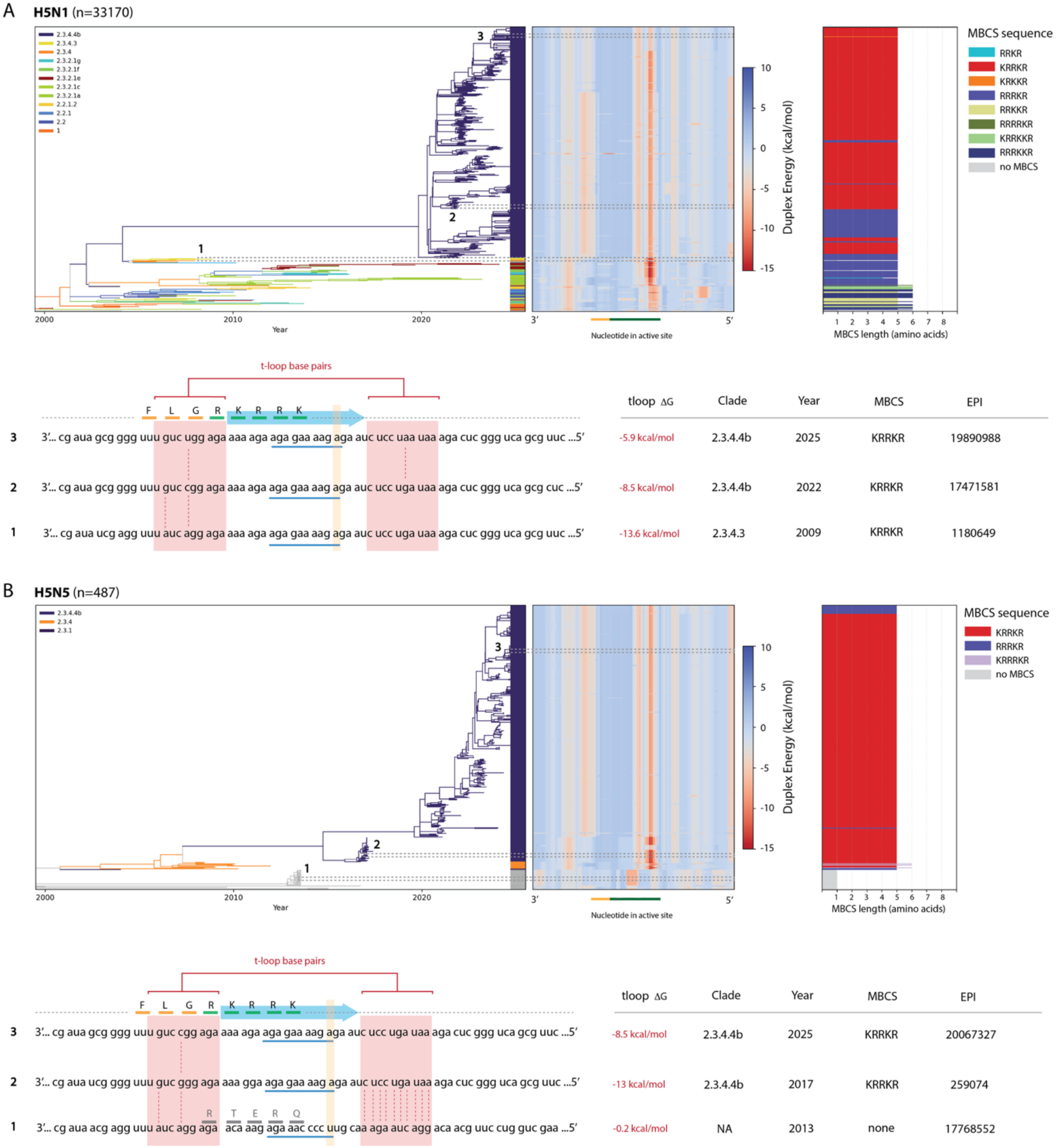
Time based phylogenies with corresponding template-loop energy potential landscapes. (**A**) A time-based phylogenetic tree was constructed from the complete H5N1 HA sequence. The tree is cropped to show only branches from 2000 onwards (for the full tree, see Fig. S6). The associated heatmap/energy landscape rows are aligned with tree nodes and averaged upon down-sampling. Gs/Gd lineage HA clade and subclade classifications are depicted by the colored branches, consistent across subsequent trees. Light grey phylogenetic branches represent non-Gs/Gd lineage HA sequences. The mapped MBCS sequence is plotted to the right of the energy heatmap. T-loops locations of three example sequences are shown at the bottom with the RNA polymerase depicted as a blue arrow, the active site as a vertical orange line, and the t-loop shaded in red. (**B**) A time-based phylogenetic tree generated using H5N5 subtype sequences. Presentation as in panel A. For the full tree, see Fig. S7.

### Phylogenetic analysis of ΔG landscape in H5N5

In contrast to H5N1, H5N5 has only been sporadically detected in wild bird populations. It arose through reassortment with the 2.3.4 clade of H5N1, which already had an MBCS, before 2010. However, LPAIV H5N5 continued to cocirculate despite the existence HPAIV H5N5. To analyze how the H5N5 sequence evolved at the ΔG level, we used all H5N5 sequences in the database (487 sequences) to build a phylogenetic tree and reveal links with the ΔG landscape. In the analysis, we observe that H5N5 sequences that lack an MBCS (gray) have broadly staggered t-loops with ΔG values between 0 and -5 kcal/mol (Fig. 5B, example 1). Moreover, the potential t-loop is located in a more 3’ position relative to sequences with an MBCS due to the lack of insertions. However, in H5N5 sequences that emerged through reassortment with H5N1, we observe a more narrowly staggered t-loop stretch, with a peak ΔG below -10 kcal/mol in most sequences (Fig. 5B). A sequence comparison shows the multiple nucleotide differences between the LPAIV H5N5 and the HPAIV H5N5 (Fig. 5B, compare examples 1 and 2). After 2020, all H5N5 sequences show a destabilized, short t-loop stagger, similar to the H5N1 2.3.4.4b clade sequences. A sequence analysis shows that this destabilization corresponds to point mutations in the t-loop duplex that are similar, but not identical to the H5N1 mutations that occurred at the same time. Based on Fig. 4, it seems likely that these destabilizing mutations spread between H5N1 and H5N5 through additional reassortment events.

### Phylogenetic analysis of ΔG profiles in H5N2, H5N6, and H5N8

To assess if the t-loop destabilizing mutations occurred once and then spread to other subtypes or if they occurred independently in time and in different subtypes, we next focused on the phylogenies of the H5N2 (Fig. S8), H5N6 (Fig. S9), and H5N8 (Fig. S10) subtypes. Between 2008 and 2010, the HPAIV H5N1 (Gs/Gd) lineage began reassorting with LPAIs, including H5N8. These isolates were first detected in poultry in China in 2010 and subsequently in other parts of Asia, Europe, and North America in 2014. An H5N6 reassortant was also reported in China in 2014, whereas H5N2 reassortants were identified in North America in 2015 (55). While all isolates of the reassortants have an MBCS, LPAI isolates of the same subtypes have cocirculated and are thus present in our dataset. Consequently, the H5N2, H5N6, and H5N8 subtypes represent an interesting sequence set to analyze the evolution of the t-loop sequence in more detail.

To analyze how the ΔG profiles of the H5N2, H5N6, and H5N8 subtypes evolved, we built phylogenetic trees and aligned them with the ΔG landscape of the HA cRNA sequence (Fig. S11). This analysis revealed that non Gs/Gd H5N2 isolates (Fig. S11A, depicted by gray phylogenetic branches) lack transient RNA structure stability within the nucleotide sequence that encodes the HA cleavage site. A weak t-loop is present in some branches of the LPAIV H5N2 clade and some MBCS-containing sequences (e.g. KRKR) that are not related to recent clades do not contain a t-loop. However, in pre-2010 isolates of the 7.2, 2.3.2.1, and 2.3.4.4 clades, transient RNA structures of high stability are present (Fig. S11A). After approximately 2015, the t-loop is destabilized in subgroups of the 2.3.4.4c and 2.3.4.4b isolates before 2020 through mutations that are different from those observed in H5N1 and H5N5 (Fig. S11A, 5A, compare examples 1 and 2).

Our H5N6 analysis also reveals destabilization patterns that are different from H5N1 (Fig. S11B). The H5N6 database consists almost entirely of isolates from clade 2.3.4.4, with only a handful of isolates belonging to the 2.3.2.1 clade (Fig. S11B). The sequence that reassorted with H5N6 before it was isolated in 2014 likely contained a t-loop with a ΔG between -10 and -15 kcal/mol, which is lower than ΔG values found in the H5N1 2.3.4.4 clade sequences (Fig. 5A). This t-loop was subsequently destabilized in subgroups of clades 2.3.4.4b, 2.3.4.4e, and 2.3.4.4g before 2020 (Fig. 5B, compare examples 1 and 2 or 3 and 4). In 2.3.4.4b, the destabilizing mutation that we observed in the 2015 isolates was identical to the mutation that occurred in 2025 H5N1 sequences, indicating converging evolution. The other 2.3.4.4b destabilizing mutations are in identical position to those that occur in H5N1, and partially identical in sequence.

In the H5N8 phylogenetic tree, we observed no destabilization in the strong t-loop present in clade 2.3.4.4c (Fig. S11C, example 1). However, destabilization occurred multiple times in clade 2.3.4.4b before 2020 (Fig. S11C, examples 2 and 4) as well as after 2020 (Fig. S11C, example 5). Sequence analysis of the mutation in the t-loop shows that the destabilization that is present in 2016 isolates involved a mutation identical to the mutation observed in H5N6 in 2015. Similarly, the destabilizing mutation present in 2021 isolates is identical to the mutation in 2024 H5N6 isolates, suggesting that reassortment may have contributed to the spread of these mutations. Overall, these analyses of the HA ΔG landscape suggest that destabilization of the t-loop may occur after MBCS emergence and that mutations in both the 3’ and 5’ parts of the t-loop duplex can arise independently in time in different subtypes, but also spread among subtypes through reassortment.

## Discussion

We previously found that the transient RNA structure landscape in IAV genes changes following reassortment of an avian IAV genome segment with a human seasonal virus (50). H5Nx IAVs infect wildlife, domesticated animals, and humans. In this study, we used phylogenetic analyses of H5Nx HA sequences to study transient RNA structure landscape after MBCS emergence. We find that after emergence of the Gs/Gd lineage, the transient RNA structure near the MBCS first gained strength. It is unclear why this occurred, but it is possible that this balanced the insertion and deletion frequency, thereby avoiding loss of the MBCS. We observed larger MBCS amino acid sequence variation in these sequences (Fig. 3, cluster 2), suggesting that the lower ΔG values enabled exploration of alternative MBCS fitness possibilities. However, prior to the expansion of H5 panzootic HA sequences, destabilization of the t-loop occurred several times in different clades. While these data suggest that after MBCS emergence, viruses evolve to destabilize t-loops, it is important to keep in mind that the sequence database used is incomplete and does not paint a full evolutionary picture of the changing ΔG landscape.

We found no apparent correlation between the ΔG landscape and the length or amino acid sequence of the MBCS. Within H5N1, most sequences with a low ΔG contain an RRRKR MBCS, while sequences with a destabilized t-loop had an KRRKR or RRRKR MBCS. Overall, this suggests to us that the length of the MBCS is not determined by the t-loop ΔG and that repeated insertions do not lead to t-loop destabilization. The t-loop appears to simply shift more 5’ of the MBCS and mutation appears to be a requirement for its removal. Together, these observations also suggest that an MBCS is “fitter” if it is no longer flanked by RNA sequences that can form a t-loop.

We here specifically focused on the evolution of t-loops near the HA MBCS. In our model (Fig.1), the t-loop plays a critical role in determining where the RNA polymerase may stall and on which nucleotide stuttering may occur. In line with this idea, we only observe nucleotide insertion in *in vitro* RNA polymerase assays when the t-loop is stabilized. We acknowledge that we currently do not know how realignment occurs, as it likely needs a force to separate the product-template RNA strands before the template can reanneal. In a recent preprint, an alternative model was proposed in which the template-product duplex alone is sufficient to explain MBCS acquisition (56). Other viral RNA polymerases have been observed to add consecutive purines while copying slippery sequences as well, enabling the expression of alternative gene products (57–59). Unfortunately, these models do not provide insight into where the energy for RNA polymerase stalling or realignment comes from. We can’t help but note that if A bases are a requirement, then a LPAIV without such A bases would never evolve to HPAIV. Overall, we therefore propose that the transient RNA landscape defines the processivity of the RNA polymerase and the likelihood that insertions/deletions occur, and that this landscape evolves in viruses encoding an MBCS.

## Methods

### In vitro activity assays

The H5N1 RNA polymerase was purified using tandem affinity purification (TAP) as described in Pitre et. al., 2025. Activity assays were resolved on 12% 8M denaturing PAGE and imaged using autoradiography. Sequences used for the activity assay are listed in Table 1.

**Table 1:**
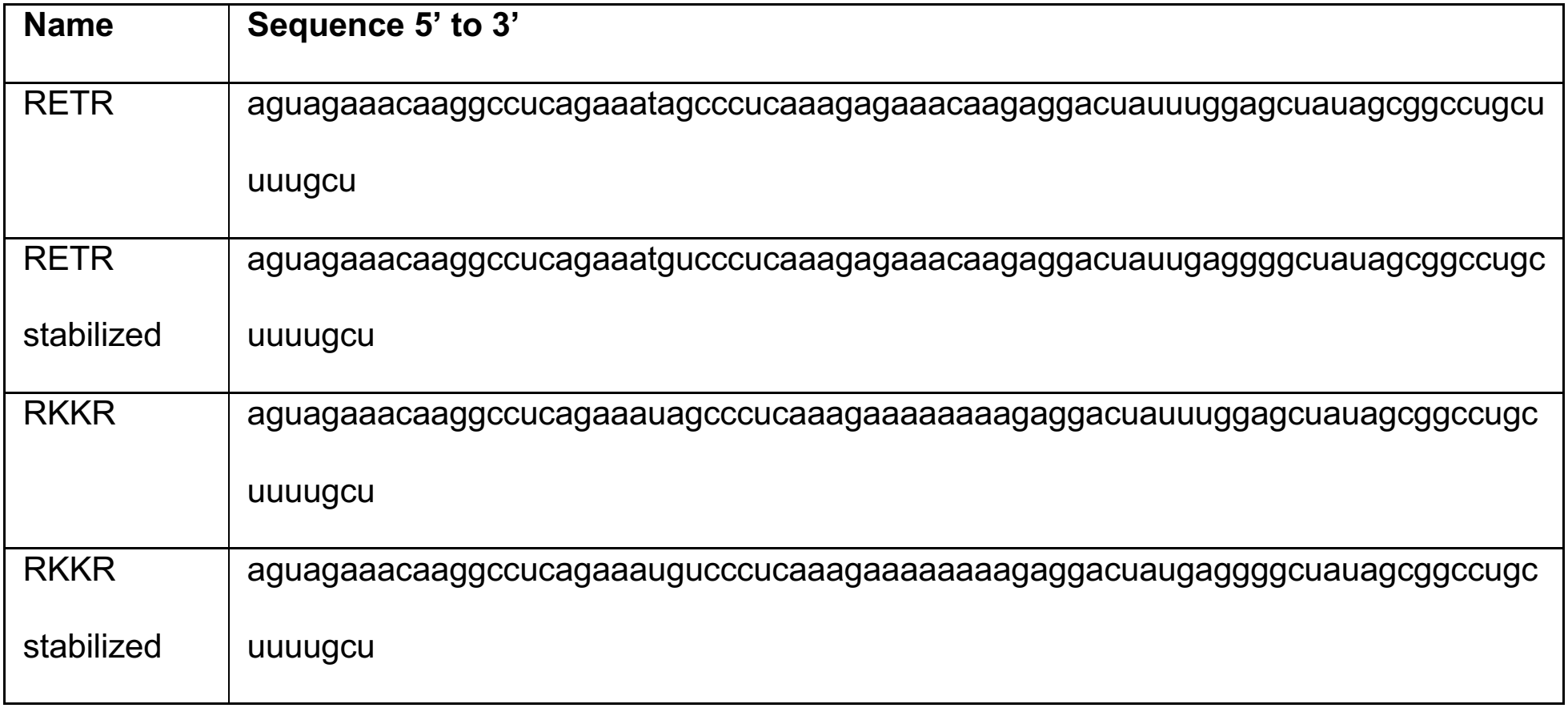
RNA sequences used for in vitro activity assays.

### Data Acquisition

A total of 43,354 complete H5 HA sequences were downloaded from GISAID on July 15, 2025 (Table S1). The dataset was subsequently filtered as described in the main text.

### Transient RNA structure prediction script

The sliding-window python script to calculate the energy landscapes was previously published in French et. al., 2022 and Rigby et. al., 2023. Computational analyses were performed on the Princeton University computer cluster. The script used is available via Zenodo.org at 10.5281/zenodo.24544054.

### Clustering of energy landscapes

Whole-dataset clustering was performed with pseudo-hierarchical k-means clustering using a top-down round-based method. After each round of k-means clustering, each cluster was analyzed for energy pattern consistency. Clusters with distinct patterns were subjected to an additional round of clustering. This process was repeated until all subclusters reached internal homogeneity at the end of round 4. The full dataset was divided into subtypes and pseudo-hierarchical k-means clustering was performed as described above with 3-12 rounds of clustering, depending on the subtype (Fig. S5).

### Phylogenetic analysis

Phylogenetic analysis was performed using MAFFT sequence alignment on the Princeton University computer cluster. Subtype-level phylogenetic trees (Fig. 5, Fig. S6-11) were calculated with IQ-TREE 3 using ModelFinder Plus, 1,000 replicates of ultrafast bootstrap (UFBoot) and 1,000 replicates of SH-like approximate likelihood ratio test (SH-aLRT) as an independent and complementary measure of branch support. The multi-subtype phylogenetic tree (Fig. 4) was calculated with IQ-TREE 3 using ModelFinder Plus and 1,000 replicates of SH-like approximate likelihood ratio test (SH-aLRT). Robust bootstrapping was not performed due to computational constraints of the large dataset. TreeTime was used to generate time-based molecular clocks to root the phylogenetic trees from IQ-TREE.

## Acknowledgements

The authors thank members of the te Velthuis lab for helpful suggestions. The authors are pleased to acknowledge that the work reported on in this manuscript was performed using Princeton University’s Research Computing resources.

## Author contributions

Conceptualization: KS, AJWtV

Methodology: KS, AJWtV

Investigation: KS, MSG, BBL

Formal Analysis: KS, QY, AJWtV

Software: KS, QY, AJWtV

Visualization: KS

Funding acquisition: BTR, MR, AJWtV

Project administration: BTR, MR, AJWtV

Supervision: BTR, MR. AJWtV

Writing – original draft: KS, AJWtV

Writing – review & editing: KS, MSG, BBL, QY, BTR, MR, AJWtV

## Data availability

The analysis scripts and associated files are available via Zenodo.org at 10.5281/zenodo.24544054.

## Supplementary materials

Supplemental information: Figures S1-S11

Supplemental Table 1

## References

1. Long JS, Mistry B, Haslam SM, Barclay WS. 2019. Host and viral determinants of influenza A virus species specificity. Nat Rev Microbiol 17:67–81.

2. Kessler S, Harder TC, Schwemmle M, Ciminski K. 2021. Influenza A Viruses and Zoonotic Events—Are We Creating Our Own Reservoirs? Viruses 13:2250.

3. Taubenberger JK, Morens DM. 2020. The 1918 Influenza Pandemic and Its Legacy. Cold Spring Harb Perspect Med 10:a038695.

4. Lycett SJ, Duchatel F, Digard P. 2019. A brief history of bird flu. Philos Trans R Soc B Biol Sci 374:20180257.

5. Luczo JM, Spackman E. 2025. Molecular Evolution of the H5 and H7 Highly Pathogenic Avian Influenza Virus Haemagglutinin Cleavage Site Motif. Rev Med Virol 35:e70012.

6. Plaza PI, Gamarra-Toledo V, Euguí JR, Lambertucci SA. 2024. Recent Changes in Patterns of Mammal Infection with Highly Pathogenic Avian Influenza A(H5N1) Virus Worldwide. Emerg Infect Dis 30:444–452.

7. Pardo-Roa C, Nelson MI, Ariyama N, Aguayo C, Almonacid LI, Gonzalez-Reiche AS, Muñoz G, Ulloa M, Ávila C, Navarro C, Reyes R, Castillo-Torres PN, Mathieu C, Vergara R, González Á, González CG, Araya H, Castillo A, Torres JC, Covarrubias P, Bustos P, van Bakel H, Fernández J, Fasce RA, Johow M, Neira V, Medina RA. 2025. Cross-species and mammal-to-mammal transmission of clade 2.3.4.4b highly pathogenic avian influenza A/H5N1 with PB2 adaptations. Nat Commun 16:2232.

8. Caserta LC, Frye EA, Butt SL, Laverack M, Nooruzzaman M, Covaleda LM, Thompson AC, Koscielny MP, Cronk B, Johnson A, Kleinhenz K, Edwards EE, Gomez G, Hitchener G, Martins M, Kapczynski DR, Suarez DL, Alexander Morris ER, Hensley T, Beeby JS, Lejeune M, Swinford AK, Elvinger F, Dimitrov KM, Diel DG. 2024. Spillover of highly pathogenic avian influenza H5N1 virus to dairy cattle. Nature 634:669–676.

9. Mostafa A, Naguib MM, Nogales A, Barre RS, Stewart JP, García-Sastre A, Martinez-Sobrido L. 2024. Avian influenza A (H5N1) virus in dairy cattle: origin, evolution, and cross-species transmission. mBio 15:e0254224.

10. Subbarao K, Klimov A, Katz J, Regnery H, Lim W, Hall H, Perdue M, Swayne D, Bender C, Huang J, Hemphill M, Rowe T, Shaw M, Xu X, Fukuda K, Cox N. 1998. Characterization of an avian influenza A (H5N1) virus isolated from a child with a fatal respiratory illness. Science 279:393–396.

11. Duan L, Campitelli L, Fan XH, Leung YHC, Vijaykrishna D, Zhang JX, Donatelli I, Delogu M, Li KS, Foni E, Chiapponi C, Wu WL, Kai H, Webster RG, Shortridge KF, Peiris JSM, Smith GJD, Chen H, Guan Y. 2007. Characterization of low-pathogenic H5 subtype influenza viruses from Eurasia: implications for the origin of highly pathogenic H5N1 viruses. J Virol 81:7529–7539.

12. Elsmo EJ, Wünschmann A, Beckmen KB, Broughton-Neiswanger LE, Buckles EL, Ellis J, Fitzgerald SD, Gerlach R, Hawkins S, Ip HS, Lankton JS, Lemley EM, Lenoch JB, Killian ML, Lantz K, Long L, Maes R, Mainenti M, Melotti J, Moriarty ME, Nakagun S, Ruden RM, Shearn-Bochsler V, Thompson D, Torchetti MK, Van Wettere AJ, Wise AG, Lim AL. 2023. Highly Pathogenic Avian Influenza A(H5N1) Virus Clade 2.3.4.4b Infections in Wild Terrestrial Mammals, United States, 2022. Emerg Infect Dis 29:2451–2460.

13. Zhao Z-M, Shortridge KF, Garcia M, Guan Y, Wan X-F. 2008. Genotypic diversity of H5N1 highly pathogenic avian influenza viruses. J Gen Virol 89:2182–2193.

14. Wan XF. 2012. Lessons from Emergence of A/Goose/Guangdong/1996-Like H5N1 Highly Pathogenic Avian Influenza Viruses and Recent Influenza Surveillance Efforts in Southern China. Zoonoses Public Health 59:32–42.

15. Bellido-Martín B, Rijnink WF, Iervolino M, Kuiken T, Richard M, Fouchier RAM. 2026. Evolution, spread and impact of highly pathogenic H5 avian influenza A viruses. Nat Rev Microbiol 24:45–60.

16. Ghafoori SM, Petersen GF, Conrady DG, Calhoun BM, Stigliano MZZ, Baydo RO, Grice R, Abendroth J, Lorimer DD, Edwards TE, Forwood JK. 2023. Structural characterisation of hemagglutinin from seven Influenza A H1N1 strains reveal diversity in the C05 antibody recognition site. Sci Rep 13:6940.

17. Kuchipudi SV, Nelli RK, Gontu A, Satyakumar R, Surendran Nair M, Subbiah M. 2021. Sialic Acid Receptors: The Key to Solving the Enigma of Zoonotic Virus Spillover. Viruses 13:262.

18. Zhao C, Pu J. 2022. Influence of Host Sialic Acid Receptors Structure on the Host Specificity of Influenza Viruses. Viruses 14:2141.

19. Liu M, Huang LZX, Smits AA, Büll C, Narimatsu Y, van Kuppeveld FJM, Clausen H, de Haan CAM, de Vries E. 2022. Human-type sialic acid receptors contribute to avian influenza A virus binding and entry by hetero-multivalent interactions. Nat Commun 13:4054.

20. Liu M, van Kuppeveld FJ, de Haan CA, de Vries E. 2023. Gradual adaptation of animal influenza A viruses to human-type sialic acid receptors. Curr Opin Virol 60:101314.

21. Cardenas M, Compton S, Caceres CJ, García-Sastre A, Perez DR, Rajao DS. 2026. MHC class II functions as a host-specific entry receptor for representative human and swine H3N2 influenza A viruses. Nat Commun 17:2560.

22. Karakus U, Mena I, Kottur J, El Zahed SS, Seoane R, Yildiz S, Chen L, Plancarte M, Lindsay L, Halpin R, Stockwell TB, Wentworth DE, Boons G-J, Krammer F, Stertz S, Boyce W, de Vries RP, Aggarwal AK, García-Sastre A. 2024. H19 influenza A virus exhibits species-specific MHC class II receptor usage. Cell Host Microbe 32:1089–1102.e10.

23. Ahn JJ, Yu TC, Dadonaite B, Radford CE, Bloom JD. 2026. Influenza hemagglutinin subtypes have different sequence constraints despite sharing extremely similar structures. bioRxiv 10.64898/2026.01.05.697808.

24. Wang W, DeFeo CJ, Alvarado-Facundo E, Vassell R, Weiss CD. 2015. Intermonomer Interactions in Hemagglutinin Subunits HA1 and HA2 Affecting Hemagglutinin Stability and Influenza Virus Infectivity. J Virol 89:10602–10611.

25. Taubenberger JK. 1998. Influenza virus hemagglutinin cleavage into HA1, HA2: No laughing matter. Proc Natl Acad Sci U S A 95:9713–9715.

26. Monne I, Fusaro A, Nelson MI, Bonfanti L, Mulatti P, Hughes J, Murcia PR, Schivo A, Valastro V, Moreno A, Holmes EC, Cattoli G. 2014. Emergence of a Highly Pathogenic Avian Influenza Virus from a Low-Pathogenic Progenitor. J Virol 88:4375–4388.

27. Charostad J, Rezaei Zadeh Rukerd M, Mahmoudvand S, Bashash D, Hashemi SMA, Nakhaie M, Zandi K. 2023. A comprehensive review of highly pathogenic avian influenza (HPAI) H5N1: An imminent threat at doorstep. Travel Med Infect Dis 55:102638.

28. Rebel JM, Peeters B, Fijten H, Post J, Cornelissen J, Vervelde L. 2011. Highly pathogenic or low pathogenic avian influenza virus subtype H7N1 infection in chicken lungs: small differences in general acute responses. Vet Res 42:10.

29. Böttcher-Friebertshäuser E, Garten W, Matrosovich M, Klenk HD. 2014. The hemagglutinin: a determinant of pathogenicity. Curr Top Microbiol Immunol 385:3–34.

30. de Bruin ACM, Funk M, Spronken MI, Gultyaev AP, Fouchier RAM, Richard M. 2022. Hemagglutinin Subtype Specificity and Mechanisms of Highly Pathogenic Avian Influenza Virus Genesis. Viruses 14:1566.

31. Stieneke-Gröber A, Vey M, Angliker H, Shaw E, Thomas G, Roberts C, Klenk HD, Garten W. 1992. Influenza virus hemagglutinin with multibasic cleavage site is activated by furin, a subtilisin-like endoprotease. EMBO J 11:2407–2414.

32. Opata MR, Lavarello-Schettini A, Semenza JC, Rocklöv J. 2025. Predictiveness and drivers of highly pathogenic avian influenza outbreaks in Europe. Sci Rep 15:20286.

33. Yuen KY, Chan PK, Peiris M, Tsang DN, Que TL, Shortridge KF, Cheung PT, To WK, Ho ET, Sung R, Cheng AF. 1998. Clinical features and rapid viral diagnosis of human disease associated with avian influenza A H5N1 virus. Lancet 351:467–471.

34. Kida Y, Okuya K, Saito T, Yamagishi J, Ohnuma A, Hattori T, Miyamoto H, Manzoor R, Yoshida R, Nao N, Kajihara M, Watanabe T, Takada A. 2021. Structural Requirements in the Hemagglutinin Cleavage Site-Coding RNA Region for the Generation of Highly Pathogenic Avian Influenza Virus. Pathogens 10:1597.

35. Spronken MI, Funk M, Gultyaev AP, de Bruin ACM, Fouchier RAM, Richard M. 2024. Nucleotide sequence as key determinant driving insertions at influenza A virus hemagglutinin cleavage sites. Npj Viruses 2:17.

36. Funk M, Spronken MI, Bestebroer TM, de Bruin ACM, Gultyaev AP, Fouchier RAM, Te Velthuis AJW, Richard M. 2024. Transient RNA structures underlie highly pathogenic avian influenza virus genesis. BioRxiv Prepr Serv Biol 2024.01.11.574333.

37. de Bruin ACM, Funk M, Spronken MI, Gultyaev AP, Fouchier RAM, Richard M. 2022. Hemagglutinin Subtype Specificity and Mechanisms of Highly Pathogenic Avian Influenza Virus Genesis. Viruses 14:1566.

38. Dupré G, Pouget B, Martinez-Pineda A, Foret-Lucas C, Bessière P, Chrétien D, Ducatez M, Vialaneix N, Hoede C, Marquet R, Gaspin C, Volmer R. 2026. Mechanism-based prediction of insertion-driven high pathogenicity avian influenza virus emergence. bioRxiv 10.64898/2026.08.27.747464.

39. Kida Y, Okuya K, Saito T, Yamagishi J, Ohnuma A, Hattori T, Miyamoto H, Manzoor R, Yoshida R, Nao N, Kajihara M, Watanabe T, Takada A. 2021. Structural Requirements in the Hemagglutinin Cleavage Site-Coding RNA Region for the Generation of Highly Pathogenic Avian Influenza Virus. Pathogens 10:1597.

40. Ito T, Goto H, Yamamoto E, Tanaka H, Takeuchi M, Kuwayama M, Kawaoka Y, Otsuki K. 2001. Generation of a Highly Pathogenic Avian Influenza A Virus from an Avirulent Field Isolate by Passaging in Chickens. J Virol 75:4439–4443.

41. Funk M, de Bruin ACM, Spronken MI, Gultyaev AP, Richard M. 2022. In Silico Analyses of the Role of Codon Usage at the Hemagglutinin Cleavage Site in Highly Pathogenic Avian Influenza Genesis. Viruses 14:1352.

42. Funk M, Spronken MI, Hutchinson RM, Arragain B, Juyoux P, Bestebroer TM, de Bruin ACM, Gultyaev AP, Fouchier RAM, Cusack S, Te Velthuis AJW, Richard M. 2026. Polymerase trapping as the mechanism of H5 highly pathogenic avian influenza virus genesis. Science 391:eadr6632.

43. Funk M, Spronken MI, Hutchinson RM, Arragain B, Juyoux P, Bestebroer TM, de Bruin ACM, Gultyaev AP, Fouchier RAM, Cusack S, Te Velthuis AJW, Richard M. 2026. Polymerase trapping as the mechanism of H5 highly pathogenic avian influenza virus genesis. Science 391:eadr6632.

44. Te Velthuis AJW, Fodor E. 2016. Influenza virus RNA polymerase: insights into the mechanisms of viral RNA synthesis. Nat Rev Microbiol 14:479–493.

45. Catchpole AP, Mingay LJ, Fodor E, Brownlee GG. 2003. Alternative base pairs attenuate influenza A virus when introduced into the duplex region of the conserved viral RNA promoter of either the NS or the PA gene. J Gen Virol 84:507–515.

46. Kouba T, Drncová P, Cusack S. 2019. Structural snapshots of actively transcribing influenza polymerase. Nat Struct Mol Biol 26:460–470.

47. Dulin D, Vilfan ID, Berghuis BA, Poranen MM, Depken M, Dekker NH. 2015. Backtracking behavior in viral RNA-dependent RNA polymerase provides the basis for a second initiation site. Nucleic Acids Res 43:10421–10429.

48. French H, Pitré E, Oade MS, Elshina E, Bisht K, King A, Bauer DLV, Te Velthuis AJW. 2022. Transient RNA structures cause aberrant influenza virus replication and innate immune activation. Sci Adv 8:eabp8655.

49. Manosas M, Xi XG, Bensimon D, Croquette V. 2010. Active and passive mechanisms of helicases. Nucleic Acids Res 38:5518–5526.

50. Rigby CV, Sabsay KR, Bisht K, Eggink D, Jalal H, Te Velthuis AJW. 2023. Evolution of transient RNA structure-RNA polymerase interactions in respiratory RNA virus genomes. Virus Evol 9:vead056.

51. French H, Pitré E, Oade MS, Elshina E, Bisht K, King A, Bauer DLV, Te Velthuis AJW. 2022. Transient RNA structures cause aberrant influenza virus replication and innate immune activation. Sci Adv 8:eabp8655.

52. Funk M, Spronken MI, Hutchinson RM, Arragain B, Juyoux P, Bestebroer TM, de Bruin ACM, Gultyaev AP, Fouchier RAM, Cusack S, Te Velthuis AJW, Richard M. 2026. Polymerase trapping as the mechanism of H5 highly pathogenic avian influenza virus genesis. Science 391:eadr6632.

53. Gultyaev AP, Richard M, Spronken MI, Olsthoorn RCL, Fouchier RAM. 2019. Conserved structural RNA domains in regions coding for cleavage site motifs in hemagglutinin genes of influenza viruses. Virus Evol 5:vez034.

54. de Bruin ACM, Funk M, Spronken MI, Gultyaev AP, Fouchier RAM, Richard M. 2022. Hemagglutinin Subtype Specificity and Mechanisms of Highly Pathogenic Avian Influenza Virus Genesis. Viruses 14:1566.

55. Hall JS, Grear DA, Krauss S, Seiler JP, Dusek RJ, Nashold SW, Webster RG. 2021. Highly pathogenic avian influenza virus H5N2 (clade 2.3.4.4) challenge of mallards age appropriate to the 2015 midwestern poultry outbreak. Influenza Other Respir Viruses 15:767–777.

56. Dupré G, Pouget B, Martinez-Pineda A, Foret-Lucas C, Bessière P, Chrétien D, Ducatez M, Vialaneix N, Hoede C, Marquet R, Gaspin C, Volmer R. 2026. Mechanism-based prediction of insertion-driven high pathogenicity avian influenza virus emergence. bioRxiv 10.64898/2026.08.27.747464.

57. Thomas SM, Lamb RA, Paterson RG. 1988. Two mRNAs that differ by two nontemplated nucleotides encode the amino coterminal proteins P and V of the paramyxovirus SV5. Cell 54:891–902.

58. Sanchez A, Trappier SG, Mahy BW, Peters CJ, Nichol ST. 1996. The virion glycoproteins of Ebola viruses are encoded in two reading frames and are expressed through transcriptional editing. Proc Natl Acad Sci U S A 93:3602–3607.

59. Rodamilans B, Valli A, Mingot A, San León D, Baulcombe D, López-Moya JJ, García JA. 2015. RNA Polymerase Slippage as a Mechanism for the Production of Frameshift Gene Products in Plant Viruses of the Potyviridae Family. J Virol 89:6965–6967.

