## Supplemental Figures for "Evolution of transient RNA structures in the influenza A virus hemagglutinin gene"

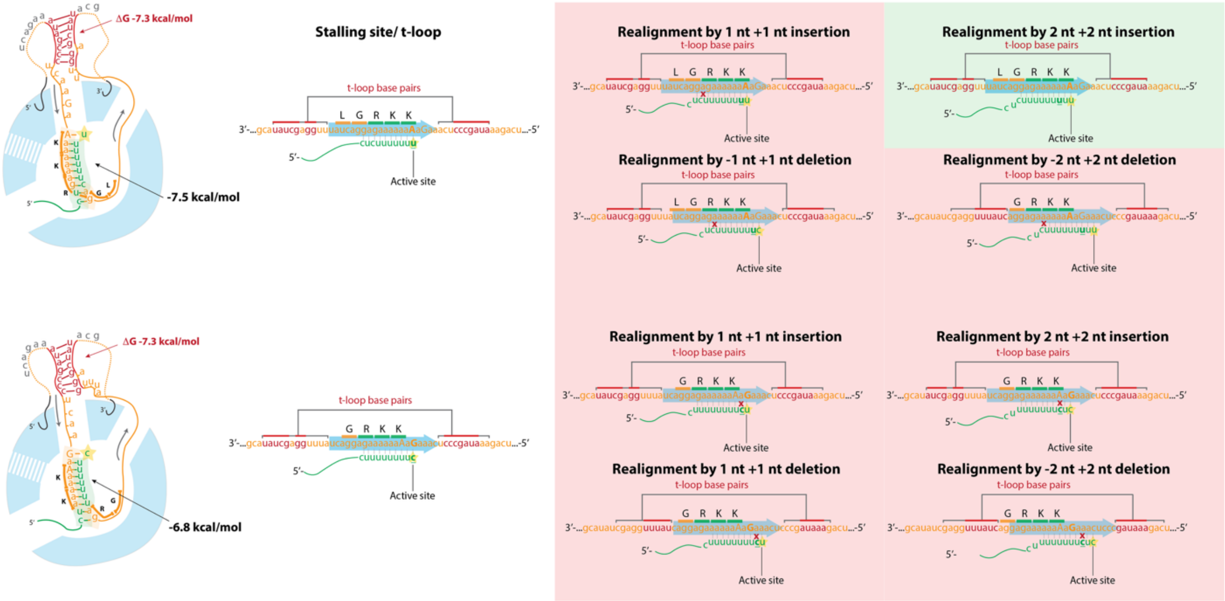


**Figure S1: Models of template-loop formation, realignment, and stuttering.** Two additional models of the RNA polymerase in different template locations (“A” and “G”) and the respective product-template duplexes that can form before and after realignment. Realignment options that require mismatches (highlighted with a red cross) are shaded red, while those that do not require mismatches are shaded green. Realignment options that may result in deletion or insertion are shown. For “a” location model see Fig. 1D.

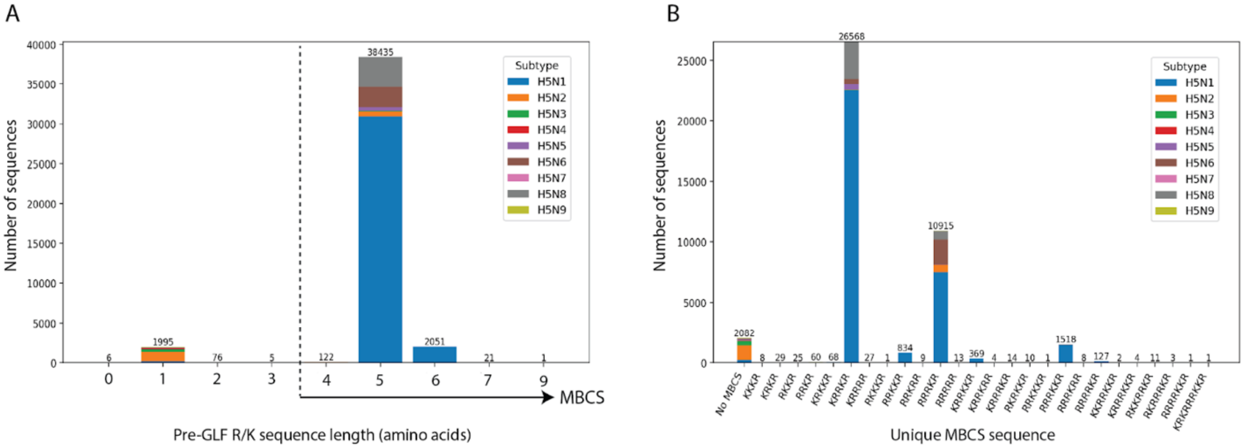


**Figure S2: Visualization of H5Nx database MBCS sequence and length distributions.** The MBCS is defined as the sequence of consecutive basic amino acids (R/K) immediately preceding the conserved “GLF” motif. (**A**) Sequences with lengths <4 basic amino acids are not classic MBCSs. We identified 1995 sequences with only one basic amino acid and a handful of sequences with 1 to 4 basic amino acids. (**B**) Distribution of 26 unique MBCS sequences ranging from 4 to 9 amino acids in length. MBCSs of 5 amino acids and sequences KRRKR/GLF and RRRKR/GLF are dominant.

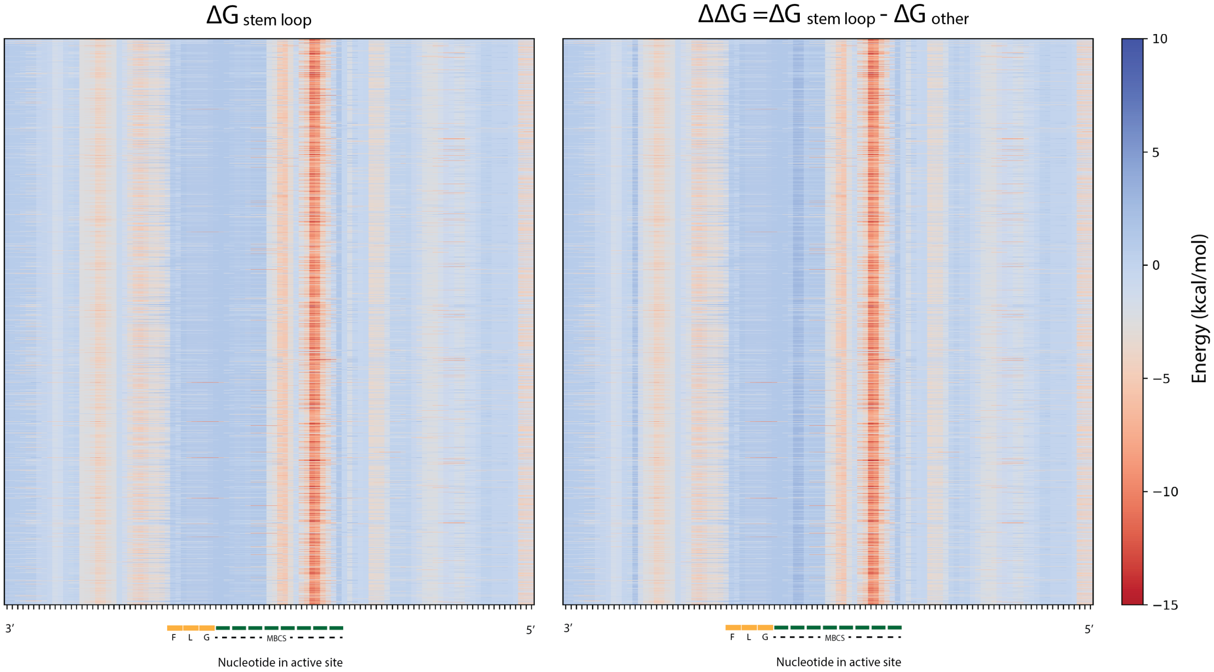



**Figure S3**: **Comparison of the per nucleotide transient RNA structure $\Delta G$ and the $\Delta G$ of competing secondary structures both upstream and downstream of the RNA polymerase.** (Left) The transient RNA structure thermodynamic landscape of each HA sequence. (Right) Analysis of the $\Delta\Delta G$ thermodynamic landscape reveals that competing structures do not change the MBCS transient RNA structure energy landscape.

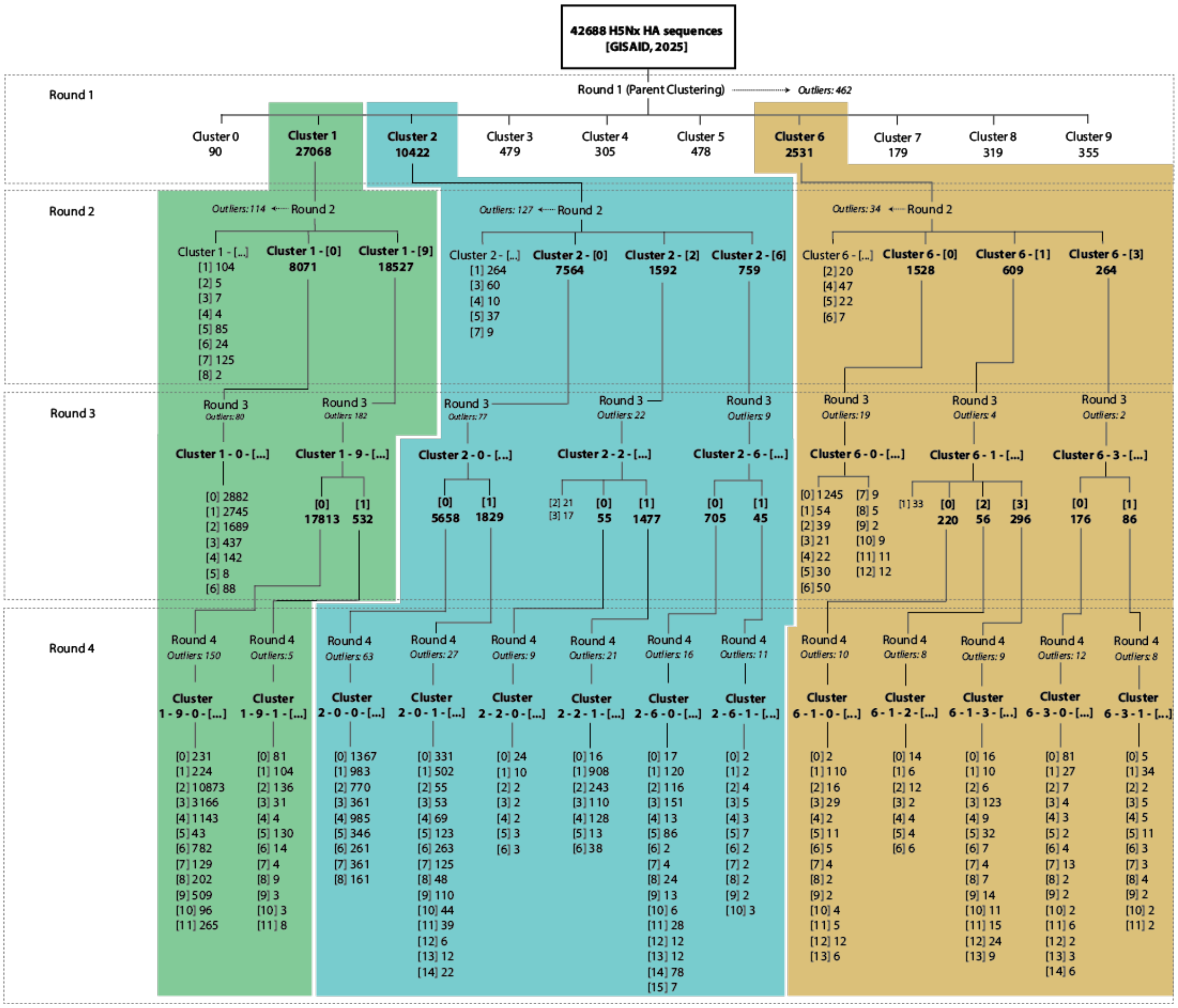


**Figure S4: H5Nx round-based k-means clustering of** $\Delta G$ **landscapes.** The pseudo-hierarchical k-means clustering of the entire flanked MBCS energy dataset enabled efficient computation through top-down round-based clustering steps. After the first round, the energy landscapes of the 10 parent clusters were observed for pattern consistency. The clusters that had distinct patterns remaining were subjected to additional clustering (parent cluster 1, 2, and 6). This process was repeated until all subclusters reached visible internal homogeneity at the end of round 4. The main parent clusters are colored according to the heatmap y-axis in Figure 3A.

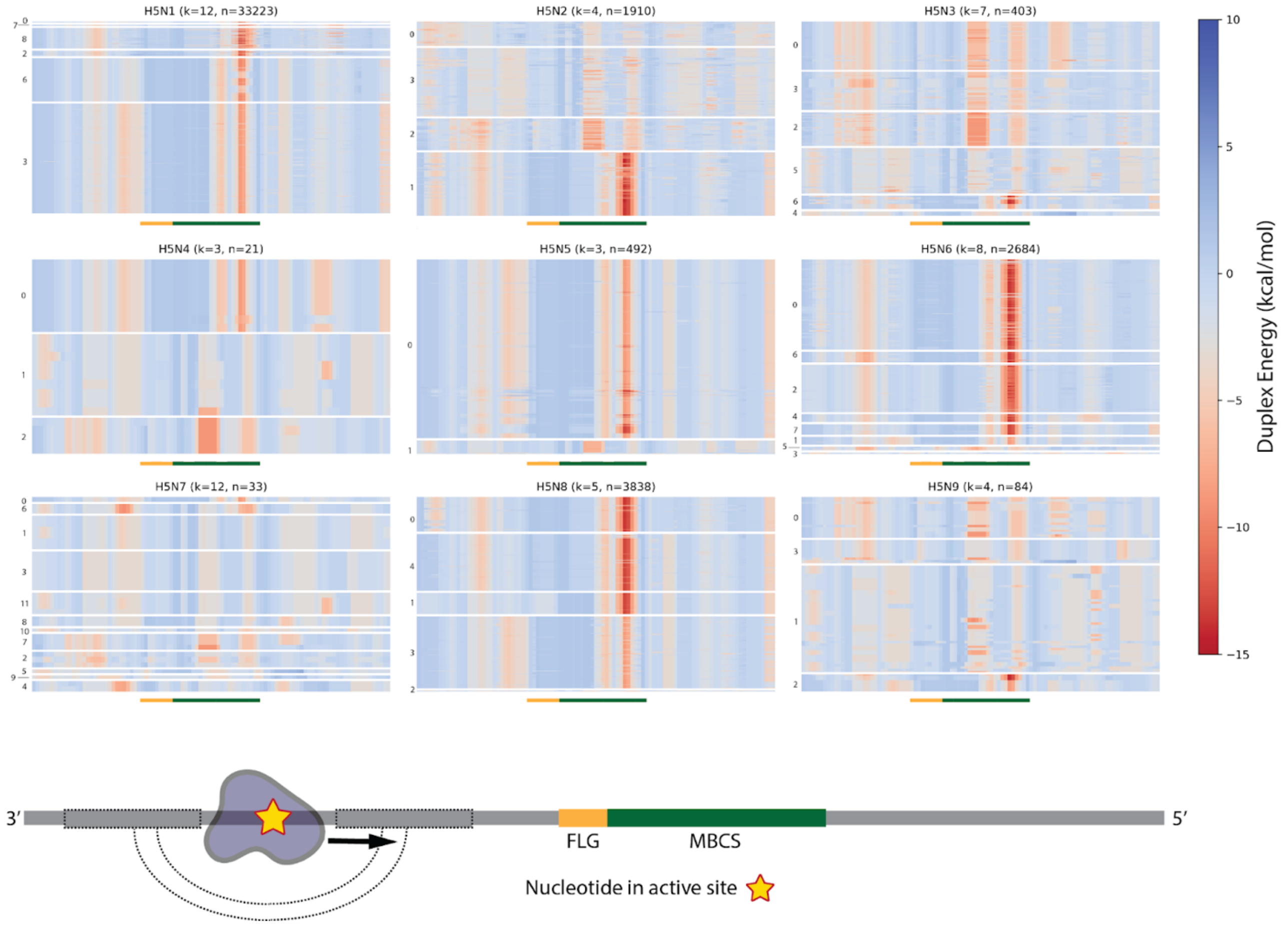


**Figure S5: Transient RNA structure** $\Delta G$ **landscapes by subtype.** The dataset was divided by subtype and clustered individually, illustrating the clear sampling bias toward specific subtypes. The number of clusters (k) is denoted alongside the number of sequences (n) for each subtype. For visualization, clusters with less than 1% of the total sequences within a subtype are not labeled along the y-axis.

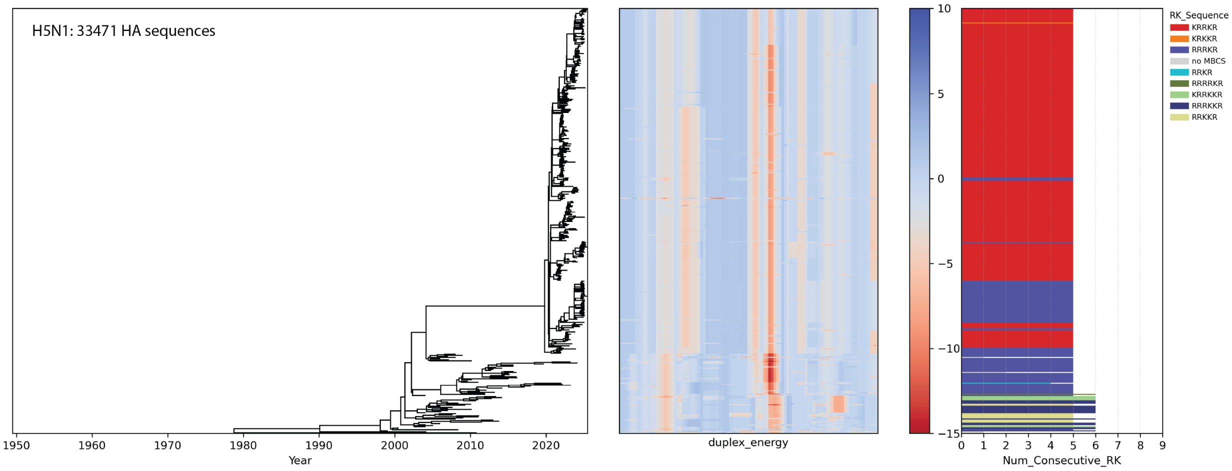


**Figure S6: Time based phylogeny and MBCS potential energy landscapes of the H5N1 subtype.**

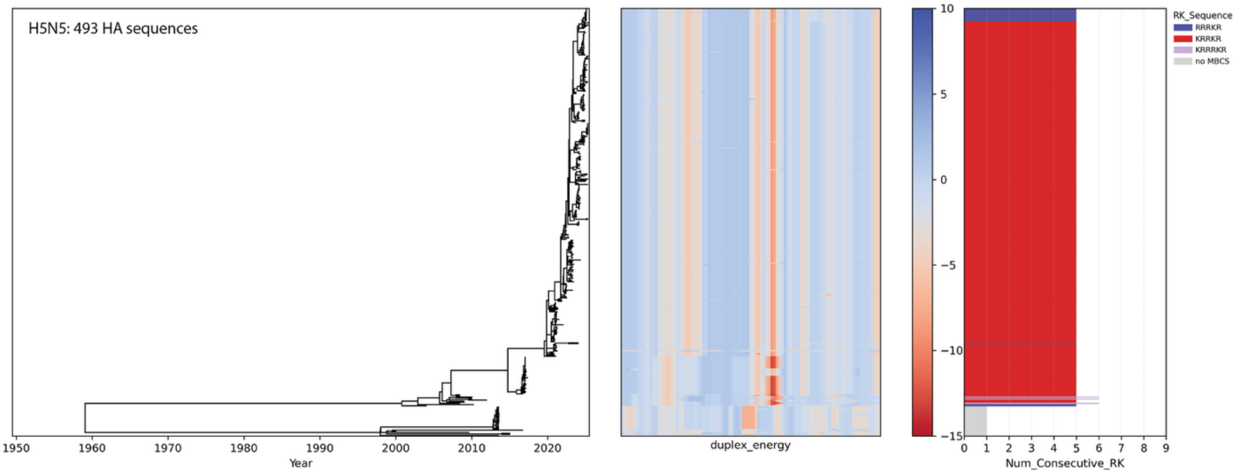


**Figure S7: Time based phylogeny and MBCS potential energy landscapes of the H5N5 subtype.**

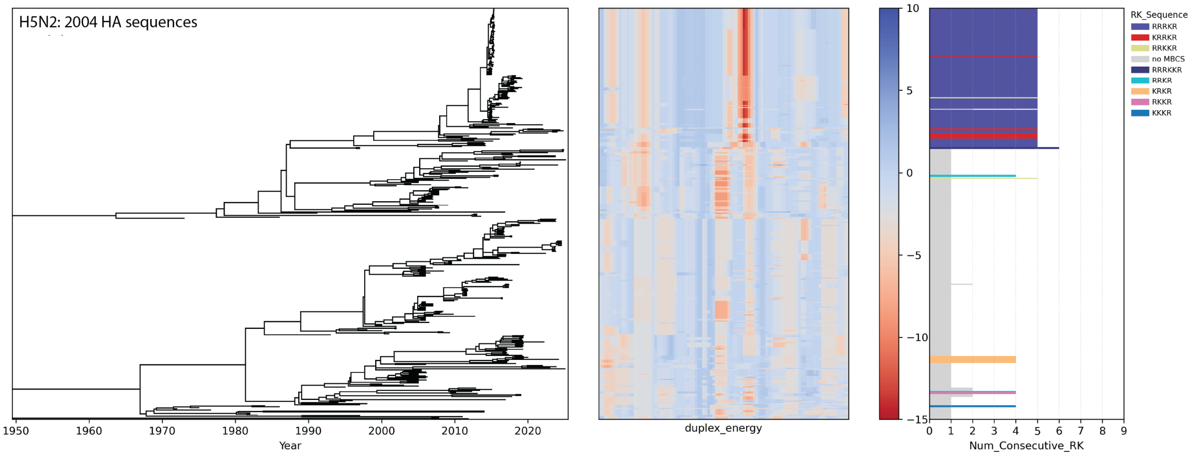


**Figure S8: Time based phylogeny and MBCS potential energy landscapes of the H5N2 subtype.**

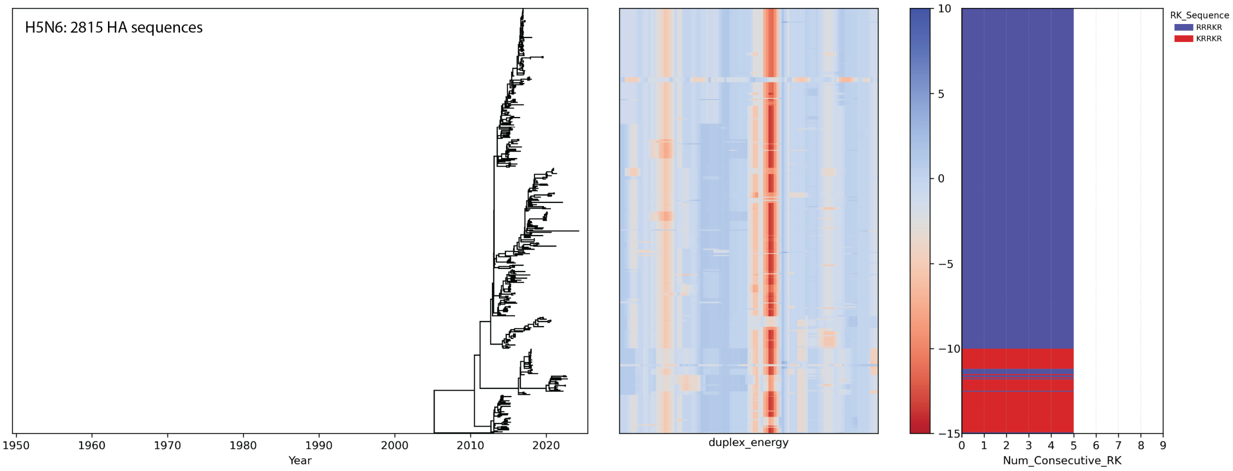


**Figure S9: Time based phylogeny and MBCS potential energy landscapes of the H5N6 subtype.**

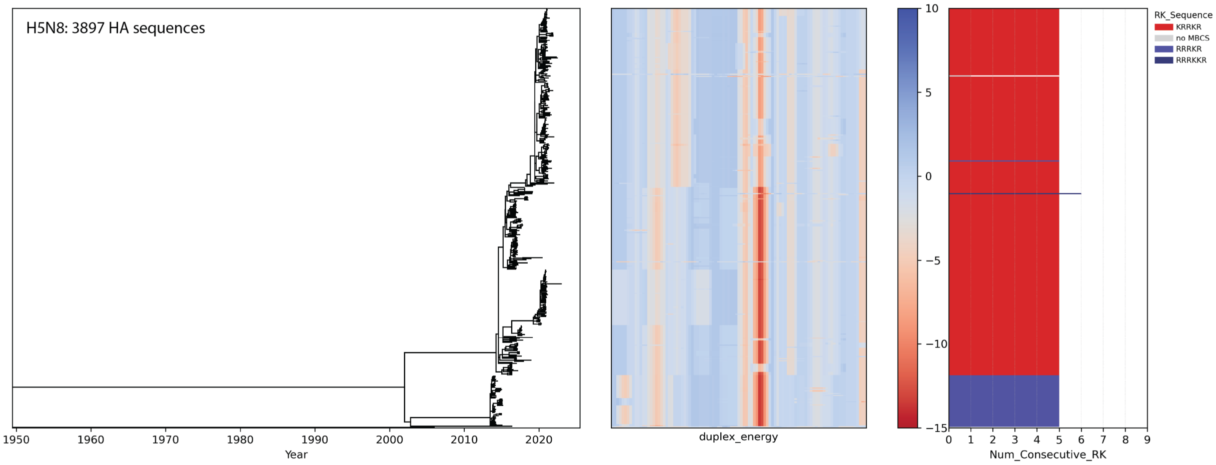


**Figure S10: Time based phylogeny and MBCS potential energy landscapes of the H5N8 subtype.**

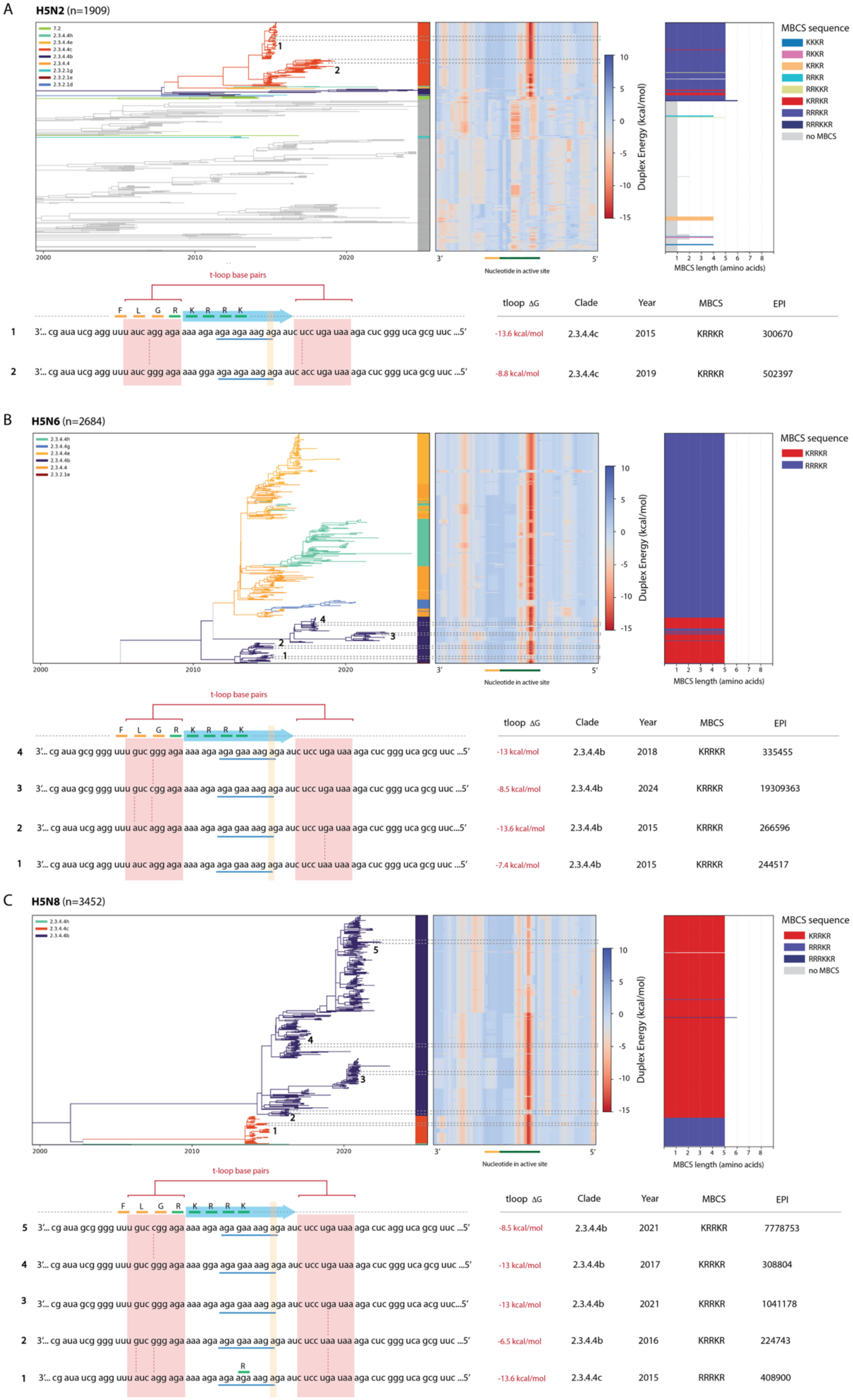


| | | tloop ΔG | Clade | Year | MBCS | EPI |
|---|---|---|---|---|---|---|
| **1** | 3′... cg aua ucg agg uuu auc agg aga aaa aga aga aga aag aga auc ucc uga uaa aga cuc ggg uca gcg uuc ...5′ | -13.6 kcal/mol | 2.3.4.4c | 2015 | KRRKR | 300670 |
| **2** | 3′... cg aua ucg agg uuu auc ggg aga aaa gga aga aga aag aga auc acc uga uaa aga cuc ggg uca gcg uuc ...5′ | -8.8 kcal/mol | 2.3.4.4c | 2019 | KRRKR | 502397 |



| | | tloop ΔG | Clade | Year | MBCS | EPI |
|---|---|---|---|---|---|---|
| **4** | 3′... cg aua gcg ggg uuu guc ggg aga aaa aga aga gaa aag aga auc ucc uga uaa aga cuc ggg uca gcg uuc ...5′ | -13 kcal/mol | 2.3.4.4b | 2018 | KRRKR | 335455 |
| **3** | 3′... cg aua gcg ggg uuu guc cgg aga aaa aga aga gaa aag aga auc ucc uga uaa aga cuc ggg uca gcg uuc ...5′ | -8.5 kcal/mol | 2.3.4.4b | 2024 | KRRKR | 19309363 |
| **2** | 3′... cg aua ucg agg uuu auc agg aga aaa aga aga gaa aag aga auc ucc uga uaa aga cuc ggg uca gcg uuc...5′ | -13.6 kcal/mol | 2.3.4.4b | 2015 | KRRKR | 266596 |
| **1** | 3′... cg aua ucg agg uuu auc agg aga aaa aga aga gaa aag aga auc ucc uaa uaa aga cuc ggg uca gcg uuc ...5′ | -7.4 kcal/mol | 2.3.4.4b | 2015 | KRRKR | 244517 |



| | | tloop ΔG | Clade | Year | MBCS | EPI |
|---|---|---|---|---|---|---|
| **5** | 3′... cg aua gcg ggg uuu guc cgg aga aaa aga aga gaa aag aga auc ucc uga uaa aga cuc agg uca gcg uuc ...5′ | -8.5 kcal/mol | 2.3.4.4b | 2021 | KRRKR | 7778753 |
| **4** | 3′... cg aua ucg ggg uuu guc ggg aga aaa gga aga gaa aag aga auc ucc uga uaa aga cuc ggg uca gcg uuc ...5′ | -13 kcal/mol | 2.3.4.4b | 2017 | KRRKR | 308804 |
| **3** | 3′... cg aua gcg ggg uuu guc ggg aga aaa aga aga gaa aag aga auc ucc uga uaa aga cuc ggg uca acg uuc...5′ | -13 kcal/mol | 2.3.4.4b | 2021 | KRRKR | 1041178 |
| **2** | 3′... cg aua ucg ggg uuu guc ggg aga aaa aga aga gaa aag aga auc ucc uaa uaa aga cuc ggg uca gcg uuc ...5′ | -6.5 kcal/mol | 2.3.4.4b | 2016 | KRRKR | 224743 |
| **1** | 3′... cg aua ucg agg uuu auc agg aga aaa aga aga aga aag aga auc ucc uga uaa aga cuc ggg uca gcg uuc ...5′ | -13.6 kcal/mol | 2.3.4.4c | 2015 | RRRKR | 408900 |

**Figure S11: Time based phylogenies and MBCS potential energy landscapes of H5N2, H5N6 and H5N8 subtypes.** Time-based phylogenetic trees were constructed from complete HA sequences for H5N2 (**A**), H5N6 (**B**), and H5N8 (**C**) subtypes with IQTREE-3. The node tips were subsequently down sampled to n=400 for visualization. The associated energy landscapes were aligned with the tree nodes and averaged upon down sampling. Gs/Gd lineage HA clade and subclade classifications are depicted by the colored branches, consistent across trees. Light grey phylogenetic branches represent non-Gs/Gd lineage HA sequences. The mapped MBCS sequence is plotted in the righthand column. T-loops locations of example sequences are shown at the bottom and depicted as in Fig. 5. Dashed boxes highlight examples of changes in the energy landscape.
